# Enteric nervous system undergoes microbiota-sensitive functional network reorganization during an early critical period

**DOI:** 10.64898/2026.12.21.773270

**Authors:** Rajlakshmi A. Sawale, Joaquín Navajas Acedo, Manish Pandey, Ethan K. Scott, Christian Hirsch, Gilles C. Vanwalleghem

## Abstract

Spontaneous neural activity occurs in the absence of inputs and shapes the development of nascent neuronal circuits. How outside stimuli are integrated and modify it during critical periods of developing circuits remains a central question. Taking advantage of the optical accessibility of the zebrafish enteric nervous system (ENS), we dissect its early developmental period when coordinated ENS activity must emerge for the larvae to feed, as the gut becomes active, and as the system is exposed to microbial colonization. Using in vivo calcium imaging to track ENS activity and graph-theoretical analysis, we reveal that larval ENS functional network maturation follows a non-linear trajectory, with network coordination increasing from pre-feeding, peaking transiently at 5 days post fertilization, then declining during the feeding period. By comparing the activity in the absence of microbiota, we show that ENS network reorganization occurs as the gut transitions toward active digestive function. Germ-free larvae displayed an altered maturation trajectory, indicating that microbial colonization occurs during a critical period of development and its absence delays the normal functional development of the gut. Single-cell RNA sequencing of ENS during the feeding period revealed microbiota-dependent transcriptional differences linked to neuronal cell state. Together, our findings identify a microbiota-sensitive critical point in ENS functional organization and suggest that microbiota provide a *zeitgeber* stimulus to shape the emergence of ENS circuit dynamics during early development.

**Highlights:** Enteric neural networks undergo dynamic reorganization from 3 to 7 dpf during early development.

ENS functional network maturation is nonlinear, with coordination peaking at 5 dpf.

Absence of microbiota alters the developmental trajectory of ENS functional networks.

Microbiota shapes transcriptional programs in enteric neurons and macrophages.

## Introduction

The nervous system must develop circuits capable of coordinated activity and meaningful behavioural output. Developing circuits must go from immature and weakly structured activity to organized population-level dynamics capable of driving reliable physiological function. In the gastrointestinal tract, this transition is particularly critical, enteric neural circuits must rapidly generate precise, spatiotemporally organized activity patterns that support digestion, immune responses, and survival from the earliest stages of life. These essential functions are governed by the enteric nervous system (ENS), part of the autonomic nervous system embedded within the gut wall, and depend on the precise spatiotemporal coordination of enteric neuronal activity (Furness, 2012; Spencer & Hu, 2020). Unlike most peripheral circuits, the ENS is capable of generating complex patterns of activity independently of central nervous system (CNS) input, leading to its colloquial name of “second brain” (Rao & Gershon, 2016). Furthermore, enteric neuropathies can lead to drastic effects on the individual, such as Hirschsprung disease in which the lack of ENS in the distal intestine requires surgery (Jensen & Frischer, 2022), or achalasia with a loss of innervation of the proximal intestine (Boeckxstaens et al., 2014).

The ENS comprises diverse neuronal subtypes and glial cells organized into interconnected plexuses that regulate intestinal motility, secretion, epithelial homeostasis, and nutrient absorption (Furness, 2012; Rao & Gershon, 2016). Through extensive interactions with smooth muscle cells, epithelial cells, immune cells, and enteroendocrine cells, enteric circuits integrate sensory information from the gut lumen to coordinate local physiological responses (Furness, 2016; Furness et al., 2014). Beyond its local functions, the ENS is in continuous bidirectional communication with the CNS via neuronal, immune, and endocrine pathways, positioning it as a central component of gut-brain communication (Mayer, 2011). Despite substantial progress in defining ENS cellular composition and developmental lineage programs, how functional neural activity emerges within this network and matures into coordinated, directional patterns capable of driving gut motility remains unknown (Ganz, 2018; Popowycz et al., 2022; Rao & Gershon, 2018).

Across developing nervous systems, neural circuits undergo a transition from immature, weakly coordinated activity to structured population dynamics as functional connectivity and network organization emerge (Blankenship & Feller, 2010). Spontaneous neural activity provides an important window into this process, revealing developing circuit organization before mature behavioural outputs are established (Dimakou et al., 2025; Kirkby et al., 2013; Ringach, 2009). The ENS shows similar early activity. In mice, enteric neurons become electrically active during embryonic development, before mature neurogenic motility is established (M. M. Hao et al., 2011) and developing enteric neural crest-derived cells generate spontaneous propagating calcium waves that contribute to network organization (M. M. Hao et al., 2017). More recently, patterned spontaneous ENS activity has been linked to early neurogenic contractile events before mature gastrointestinal motor patterns emerge (Dershowitz et al., 2026). Despite this early spontaneous activity, how initially immature enteric neuronal activity transforms into a functional network capable of generating coordinated and directional activity, and how this organization develops over time in the presence of outside stimuli, remains poorly understood. Addressing these questions is critical, as coordinated enteric neuronal activity ultimately underlies organized gastrointestinal motility and is fundamental to gastrointestinal function.

ENS development occurs within a rapidly changing biological environment shaped by colonization of the gut microbiome. A growing body of evidence demonstrates that microbial communities exert profound influences on host physiology and nervous system development (Gan et al., 2024; Ramadan et al., 2025; Yassin et al., 2025). Central to these interactions is the microbiota-gut-brain axis, the bidirectional communication network linking the gut microbiome, the ENS, and the CNS through neural, immune, and endocrine pathways (Cryan & Dinan, 2012; Ramadan et al., 2025; Valles-Colomer et al., 2019). Alterations in gut microbial composition have been linked to gastrointestinal disorders such as inflammatory bowel disease (IBD) and colorectal cancers (Banfi et al., 2021). Notably, gastrointestinal dysfunction frequently co-occurs with neurological and psychiatric disorders, ranging from neurodevelopmental conditions such as autism spectrum disorder (ASD) (Buie et al., 2010; Chaidez et al., 2014; Madra et al., 2020), to anxiety, depression, and neurodegenerative diseases like Parkinson’s disease (Warnecke et al., 2022; Westfall et al., 2017). Despite these associations, the causal mechanisms linking microbial signals, ENS circuit function, and nervous system outcomes remain largely unresolved. Given the ENS’s unique position as an intermediary between the gut microbiome and the CNS, understanding how microbial cues influence its functional maturation is essential.

Progress in studying ENS functional maturation has been limited in part by the difficulty of imaging enteric activity in vivo in mammalian systems, where internal development and tissue opacity restrict longitudinal, high-resolution functional measurements (Vanwalleghem et al., 2018). The larval zebrafish provides a powerful alternative model, combining external development and optical transparency during early life stages. The zebrafish gut is structurally and developmentally conserved with that of mammals, including features absent in mice models, such as best4+ epithelial cells (Andersen-Civil et al., 2023; Sur et al., 2023; Wallace et al., 2005; Willms et al., 2026). Importantly, zebrafish can be readily raised under germ-free conditions, enabling direct interrogation of microbiome-dependent influences on early ENS development (Melancon et al., 2017; Pham et al., 2008).

Here, we systematically characterized how the ENS neuronal network functionally matures in zebrafish larvae from 3 to 7 days post-fertilization (dpf) using light-sheet calcium imaging with single-neuron resolution. By tracking spontaneous activity across hundreds of enteric neurons, we characterized how ENS activity patterns evolve over development. To extract structure from these dynamics, we applied graph-theoretic analyses to reveal developmental changes in functional connectivity and network organization (Nelson & Bonner, 2021; Sporns, 2018). Finally, by comparing conventionalized and germ-free larvae, we examined how the absence of the gut microbiome affects ENS network maturation and the associated single-cell transcriptional landscape. Together, our findings define core principles governing enteric circuit functional maturation and identify microbiome-dependent mechanisms shaping ENS network architecture at a critical point of gut maturation.

## Results

### Spontaneous ENS activity evolves dynamically throughout early development and is altered in the absence of gut microbiota

To investigate how functional activity emerges in the developing ENS, we performed volumetric calcium imaging of the ENS in zebrafish larvae from 3 to 7 dpf (Figure 1A). This developmental window spans the transition from yolk-dependent nutrition to exogenous feeding, during which coordinated ENS activity becomes increasingly important for gastrointestinal function. Enteric neuronal activity was monitored using the nuclear-targeted calcium indicator *H2B-GCaMP6s,* allowing individual neuronal nuclei to be resolved *in vivo* within the intact gut (Chen et al., 2013). Spontaneous calcium activity was recorded from the mid and distal intestine of live, agarose-embedded larvae for 10 minutes per animal, enabling continuous volumetric imaging of the entire ENS at two volumes per second (Figure 1B,C). Volumetric sequences were motion-corrected using deformable registration, to correct for the gut motion, prior to neuronal segmentation and fluorescence extraction (Figure 1D), and segmented neurons were mapped to their spatial positions and ordered by activity timing to visualize the spatiotemporal organization of population activity across the gut (Figure 1E).

**Figure 1:**
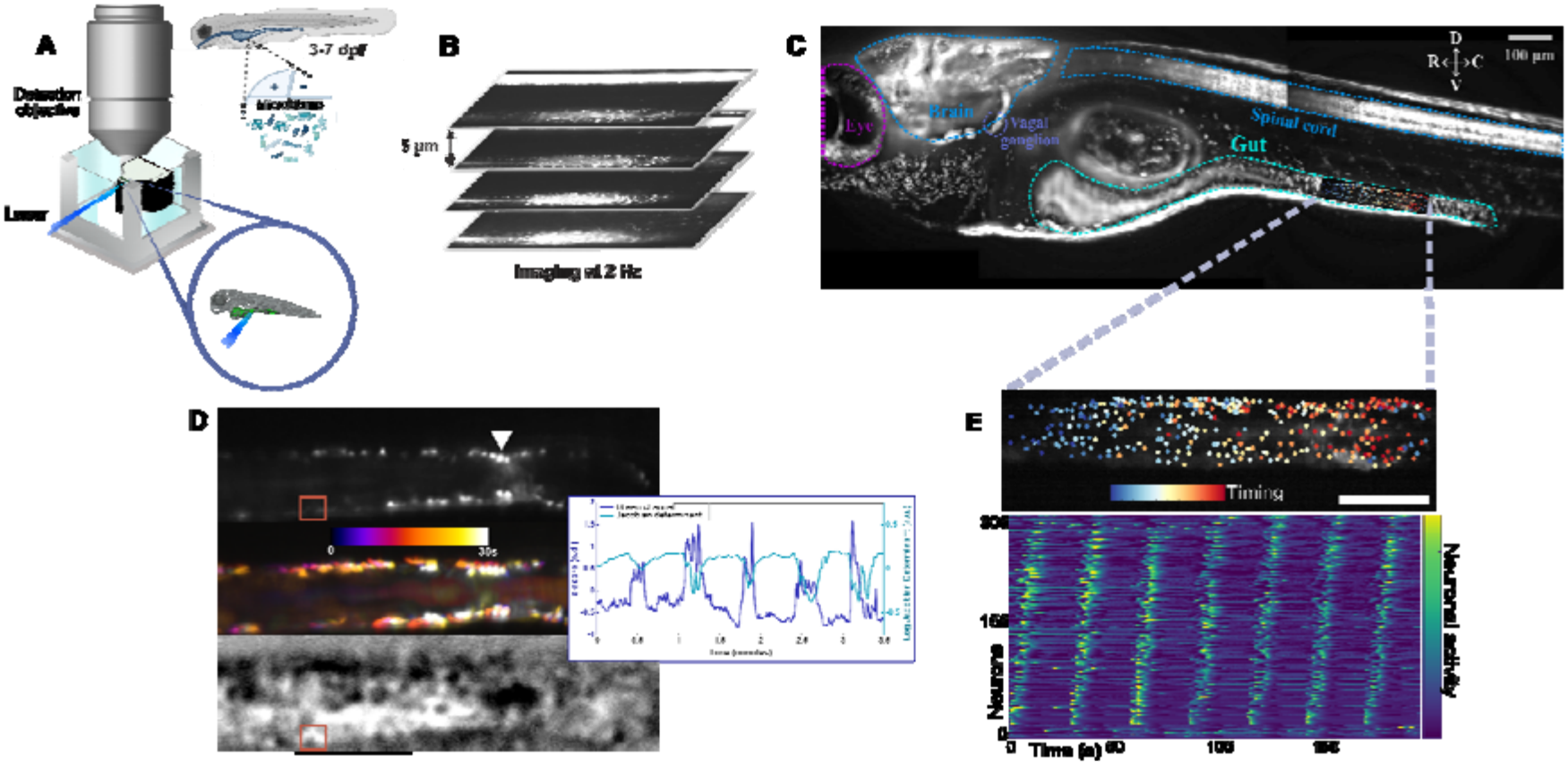
Imaging of the enteric nervous system in larval zebrafish. (A) Schematic of the imaging setup. Agarose-embedded zebrafish larvae at 3-7 dpf were imaged in the sagittal plane using light-sheet microscopy for ∼10 min. (B) Volumetric sagittal image stacks with enough planes to span the dorsoventral depth of the ENS were acquired at 5 µm z-intervals and sampled at 2 Hz by adapting the time between planes. (C) Sagittal max intensity projection image of a 6 dpf larva expressing nuclear-targeted *H2B-GCaMP6s* transgene. Gut, brain, spinal cord and eye are indicated. Scale bar = 100 µm. (D) Representative motion correction of the larval intestine using deformable registration. Top: Example image from calcium imaging of the intestine in a 6dpf larval zebrafish, the arrowhead indicates a contraction point during peristalsis. Middle: Temporal colour code of 30s of activity in the gut, we can visualize the movement of the bolus in the gut. As well as how the position of neurons changes over time. Bottom: Example image of the log of the Jacobian determinant from the motion correction vector field obtained by Greedy registration (Yushkevich et al., 2016). The pixel value indicates the strength of the warp between the moving image and the reference, where white areas (positive) indicate expansion of the tissue and black areas (negative) indicate contractions. Right: Traces of the (z-scored) green channel fluorescence in blue (post correction), and log Jacobian determinant in red from the red ROI in A and C. We can see that the information extracted from the green channel is contaminated with calcium spikes, whereas the Jacobian determinant gives a more precise quantification of movement. (E) Individual neurons from the posterior gut color-coded for the timing of their firing from early (blue) to late (red), it shows the propagation of firing driving peristaltic waves. Bottom, z-scored fluorescent traces from the 350 neurons above, ordered by their firing timing.

This spatiotemporal organization changed markedly over development. At 3 dpf, activity was predominantly sparse and sporadic, with relatively little coordination across the population (Figure 2A). The directionality of propagation also became progressively organized. At 3 dpf, events propagated in both rostrocaudal and caudorostral directions, whereas by 6 dpf activity was predominantly rostrocaudal, coinciding with the emergence of increasingly coordinated, and large scale, intestinal motility (Figure 2A). As development progressed, activity became increasingly synchronized, and by 5-7 dpf prominent wave-like events recruited large groups of enteric neurons (Figure 2B). Across stages, spontaneous ENS activity comprised both isolated calcium transients and episodes of coordinated population activity (Figure. 2B, E). Early ENS development is therefore marked by a pronounced reorganization of its coordinated spatiotemporal structure.

**Figure 2:**
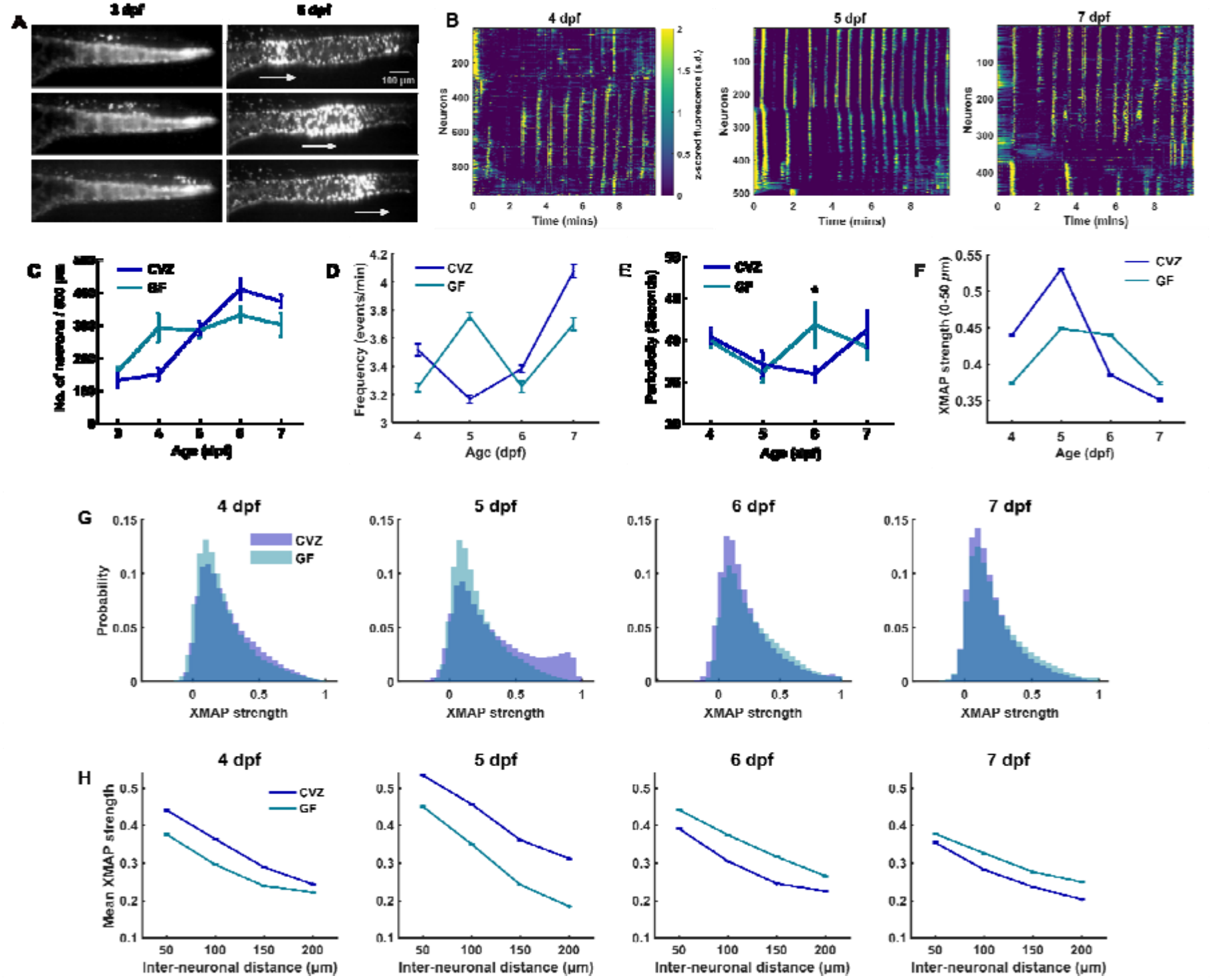
Spontaneous ENS activity and functional interactions change across development and microbial status. (A) Representative successive frames of spontaneous ENS activity at 3 dpf (left, the auto-fluorescent yolk is also visible) and 6 dpf (right). Activity is sparse at 3 dpf, whereas coordinated, propagating population activity is evident at 6 dpf. Arrows indicate the direction of propagation. Scale bar = 100 µm. (B) Raster plots of spontaneous ENS activity at 4, 5 and 7 dpf. Each row represents an individual neuron, and the x-axis denotes time (min). Isolated calcium events and coordinated population activity, seen as straight lines, associated with propagating waves are evident across development. (C) Enteric neuron numbers increase at similar rate from 3 to 7 dpf in conventionalized (CVZ) and germ-free (GF) larvae (CVZ: 3 vs 5 dpf, p = 0.011; 3 vs 6 and 7 dpf, p < 0.0001; 4 vs 5 dpf, p = 0.0084; 4 vs 6 and 7 dpf, p < 0.0001; 5 vs 6 dpf, p = 0.012; all other comparisons, not significant; GF: 3 vs 6 dpf, p = 0.0068; 3 vs 7 dpf, p < 0.0331; all other comparisons, not significant; one-way ANOVA, Tukey’s multiple comparisons test. CVZ vs GF: 4 dpf, p < 0.011, other comparisons, not significant; Two-way ANOVA, Bonferroni’s correction). (D) Calcium-event frequency decreases from 4 to 5 dpf in CVZ larvae, remains relatively low at 6 dpf and increases at 7 dpf. GF larvae show an increase at 5 dpf, a decrease at 6 dpf and a subsequent rise at 7 dpf (CVZ: 4 vs 5 dpf, p < 0.0001; 4 vs 6 dpf, not significant; 4 vs 7 dpf, p < 0.0001; 5 vs 6 dpf, 5 vs 7 and 6 vs 7 dpf, p < 0.0001; GF: 4 vs 5 dpf, p < 0.0001; 4 vs 6 dpf, not significant; 4 vs 7 dpf, 5 vs 6 dpf, 6 vs 7 dpf, p < 0.0001; 5 vs 7 dpf, not significant; one-way ANOVA, Tukey’s multiple-comparisons test. CVZ vs GF: 4 dpf, 5 dpf and 7 dpf, p < 0.0001; 6 dpf, p = 0.035; two-way ANOVA, Bonferroni correction). (E) Periodicity of coordinated ENS activity shows similar developmental trajectories in CVZ and GF larvae from 4-7 dpf, with GF larvae exhibiting significantly longer periodicity at 6 dpf (CVZ vs GF: 4, 5 and 7 dpf, not significant; 6 dpf, p = 0.0337; two-way ANOVA, Bonferroni correction). (F) Short-range XMAP strength (0-50 μm) increases from 4-5 dpf in CVZ larvae and declines at 6-7 dpf; whereas GF larvae show an attenuated increase around 5-6 dpf and further decline at 7 dpf. (CVZ: all age comparisons, p < 0.0001; GF: all age comparisons except 4 vs 7 dpf, p < 0.0001; 4 vs 7 dpf, p = 0.9967; one-way ANOVA, Tukey’s multiple-comparisons test. CVZ vs GF: 4, 5, 6 and 7 dpf, p < 0.0001; two-way ANOVA, Bonferroni correction). (G) Probability distribution of pairwise cross-map strengths. They shift towards higher values at 5 dpf in CVZ larvae, whereas this shift is attenuated in GF larvae and higher strengths persist at later stages. CVZ and GF distributions differ at all ages (4 dpf, D = 0.076; 5 dpf, D = 0.171; 6 dpf, D = 0.101; 7 dpf, D = 0.069; all p < 0.0001, two-sample Kolmogorov-Smirnov test; D, Kolmogorov-Smirnov statistic). (H) Cross-map strength compared to inter-neuronal distance. The strength decreases with inter-neuronal distance at all ages. Coupling is lower in GF larvae at 4-5 dpf but higher at 6-7 dpf relative to CVZ larvae (CVZ vs GF at 0-50, 50-100, 100-150 and 150-200 μm: p < 0.0001 for all distance bins at 4, 5, 6 and 7 dpf; two-way ANOVA, Bonferroni correction). *(Error bars are SEM. CVZ, conventionalized; GF, germ-free)*

We next asked whether this developmental trajectory depends on microbial colonization by comparing conventionalized (CVZ) and germ-free (GF) larvae (Figure 2C-H). Enteric neuron numbers, counted by hand to avoid missing inactive neurons from automated detection, increased progressively from 3 to 7 dpf in both conditions (Figure 2C), indicating continued growth of the ENS. At 3 dpf, however, the number and activity of detectable enteric neurons varied substantially between animals, with some larvae containing only sparse neuronal populations, consistent with the zebrafish ENS as still undergoing active colonization and maturation at this stage (Baker et al., 2022; Holmberg et al., 2004). The limited number of reliably segmented neurons precluded robust downstream network analysis, and 3 dpf larvae were excluded from subsequent quantitative analyses.

From 4 dpf onwards, calcium-event frequency, computed from z-score normalized fluorescence traces, followed a non-monotonic trajectory in both groups that diverged in form (Figure 2D). CVZ frequency decreased from 4 to 5 dpf, remained low at 6 dpf, and increased sharply by 7 dpf, whereas frequency instead rose at 5 dpf, fell at 6 dpf, and increased again at 7 dpf in germ-free larvae. Microbial status thus altered the developmental pattern of spontaneous activity rather than producing a uniform increase or decrease. Periodicity, as measured by the inter-wave intervals, remained steady in CVZ, but increased transiently in GF larvae at 6 DPF, showing a transient slowing of the normal peristalsis (Figure 2E).

To capture nonlinear relationships between neuronal dynamics, we applied empirical dynamic modelling-based cross-mapping (XMAP) to our data (Takahashi et al., 2021). The cross-mapping strength quantifies the extent to which the dynamics of one neuron can be reconstructed from another, providing a measure of pairwise nonlinear functional coupling. Short-range XMAP strength (0-50 μm) showed a transient peak at 5 dpf in CVZ larvae, followed by a marked decline at 6-7 dpf (Figure 2F). GF larvae showed an attenuated peak around 5-6 dpf, which declined at 7 dpf. Consequently, XMAP strength was higher in CVZ larvae at 4-5 dpf but higher in GF larvae at 6-7 dpf. Similarly, in CVZ larvae, the distribution of XMAP shifted towards higher strength at 5 dpf before shifting toward lower values at 6-7 dpf (Figure 2G, similar with correlation coefficients Figure S1). GF larvae did not show the same shift at 5 dpf, but their distributions remained steady across development.

Functional interactions were strongly distance-dependent, with cross-map strength decreasing with increasing inter-neuronal distance at all ages examined (Figure 2H). In CVZ larvae, cross-map strength increased from 4 to 5 dpf and declined thereafter as seen in 2G. GF larvae followed a distinct developmental trajectory, with weaker coupling than CVZ at 4-5 dpf but comparatively stronger coupling at 6-7 dpf. Thus, microbial status altered the developmental profile of functional coupling, with the greatest divergence between conditions occurring around the onset of feeding (5-6 dpf) across multiple metrics.

Together, these analyses reveal a non-monotonic trajectory of ENS functional maturation: The absence of microbiota alters the heightened pairwise-coordination trajectory, attenuating the 5 dpf rise in functional organization while pairwise interactions remain comparatively elevated at later stages, indicating that microbial colonization shapes the timing and progression of ENS network maturation.

### ENS network architecture and collective dynamics are reorganized across development and shaped by the microbiota

To determine how developmental changes in pairwise interactions affected the functional circuit level organization, we represented each ENS as a functional network, with individual neurons as nodes and functional interactions between neuron pairs as edges. Pairwise interaction strengths were assembled into weighted interaction matrices (Figure 3A), from which binary adjacency matrices were generated by thresholding cross-map strengths at ≥0.3 (Figure 3B, Figure S2) and network graphs were constructed and visualized (Figure 3C). We then quantified the developmental organization of these networks using graph-theoretical measures.

**Figure 3:**
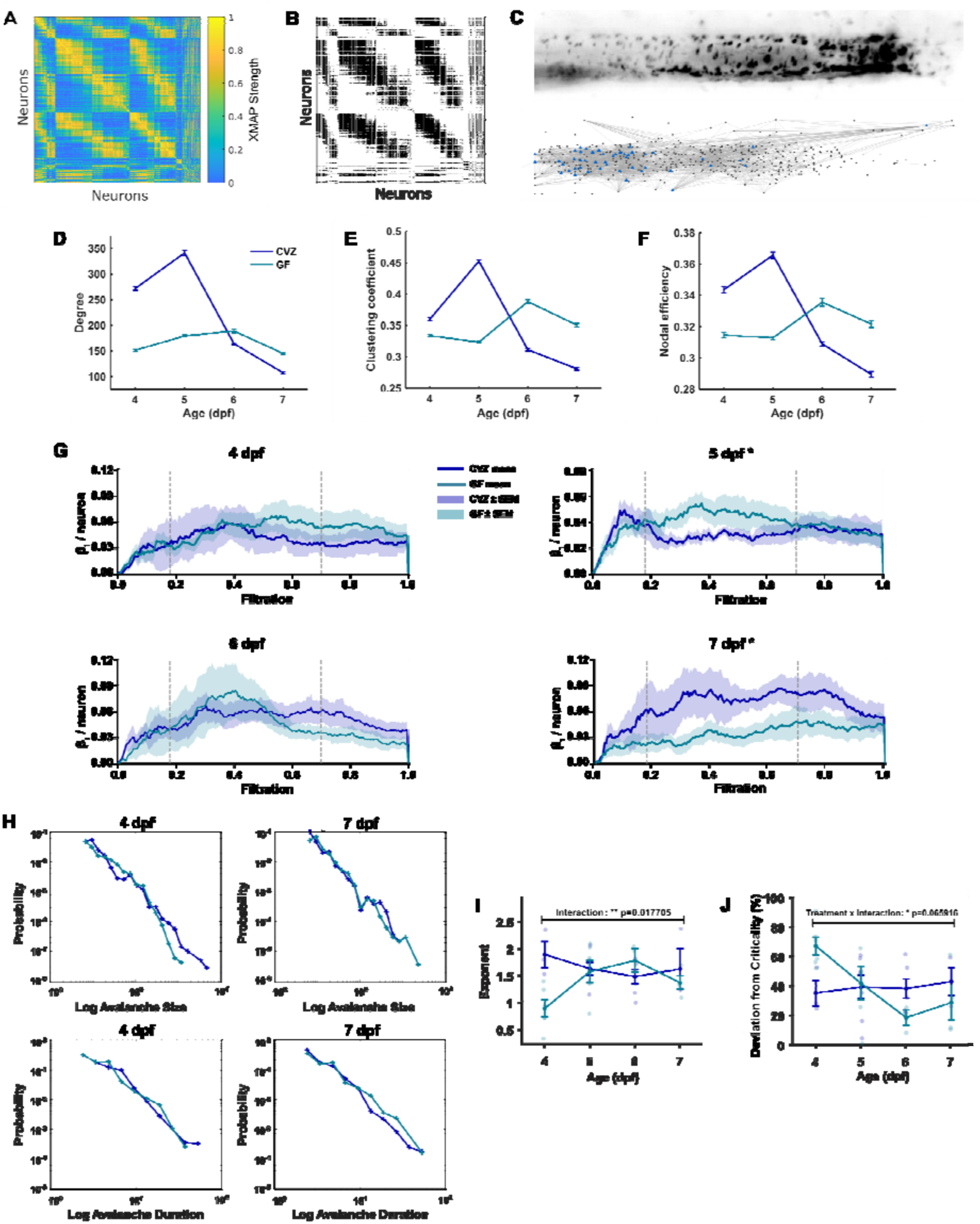
ENS network architecture and collective dynamics reorganize across development and are shaped by the microbiota. (A) Representative weighted interaction showing neuron-to-neuron relationships in 6 dpf fish. Colour bar indicates cross-mapping strength. (B) Binarized adjacency matrix generated by thresholding the interaction matrix in **A**, defining the functional network used for graph-theoretical analysis. (C) Top: Representative maximum intensity projection image of the hindgut of a 6 dpf zebrafish larva. Bottom: Graph representation of the hindgut ENS. Nodes represent individual enteric neurons and edges indicate functional connections between neurons. Blue triangles denote high-degree neurons. (D) Mean degree increases from 4 to 5 dpf in CVZ larvae and decreases at 6-7 dpf. In GF larvae, this transient increase at 5 dpf is attenuated, with comparatively higher degree at 6-7 dpf (CVZ: all age comparisons, p < 0.0001; GF: 4 vs 5, 4 vs 6, 5 vs 7 and 6 vs 7 dpf, p < 0.0001; 4 vs 7 dpf, not significant; 5 vs 6 dpf, p = 0.020; one-way ANOVA, Tukey’s multiple-comparisons test. CVZ vs GF: 4, 5, 6 and 7 dpf, p < 0.0001; two-way ANOVA, Bonferroni correction). (E) Mean clustering coefficient peaks from 4 to 5 dpf in CVZ larvae and decreases thereafter. GF larvae do not show the pronounced 5 dpf increase observed in CVZ larvae and display comparatively higher clustering at later developmental stages (CVZ: all age comparisons, p < 0.0001; GF: 4 vs 5 dpf, p = 0.0035; all other age comparisons, p < 0.0001; one-way ANOVA, Tukey’s multiple-comparisons test. CVZ vs GF: 4, 5, 6 and 7 dpf, p < 0.0001; two-way ANOVA, Bonferroni correction). (F) Mean nodal efficiency increases at 5 dpf in CVZ larvae and subsequently decreases at 6-7 dpf. In GF larvae, the 5 dpf increase is attenuated and nodal efficiency remains comparatively elevated at later stages (CVZ: all age comparisons, p < 0.0001; GF: 4 vs 5 dpf, not significant; 4 vs 6, 5 vs 6 and 6 vs 7 dpf, p < 0.0001; 4 vs 7 dpf, p = 0.035; 5 vs 7 dpf, p = 0.0018; one-way ANOVA, Tukey’s multiple-comparisons test. CVZ vs GF: 4, 5, 6 and 7 dpf, p < 0.0001; two-way ANOVA, Bonferroni correction). (G) Normalized Betti-1 (β₁/neuron) curves across the filtration show age-dependent differences in ENS network topology between CVZ and GF larvae. Shaded regions indicate SEM; the horizontal axis represents the normalized rank of retained edges added from strongest to weakest, and dashed vertical lines indicate the tested filtration interval [0.18, 0.70] (CVZ vs GF: 5 dpf, *p.adjust* = 0.0484; 7 dpf, *p.adjust* = 0.0150; 4 dpf, *p.adjust* = 0.4690; 6 dpf, *p.adjust* = 0.3867; global multiplier-bootstrap test with 20,000 Gaussian multiplier draws, Benjamini-Hochberg correction). (H) Avalanche size (top) and duration (bottom) distribution, for larvae at 4 and 7dpf. The distribution follows a power law at all ages, and in both GF and CVZ larvae. (I) Avalanche size-duration scaling exponents across age and treatment from 4 to 7dpf, each dot is an individual fish. Interaction between age and treatment was significant (p=0.017705, one-way ANOVA). (J) Avalanche deviation from criticality coefficient, from 4 to 7 dpf, each dot is an individual fish. The interaction between treatment and age was significant (p-value= 0.065916, one-way ANOVA).

Mean degree, which measures the number of connections associated with each neuron, peaked at 5 dpf in CVZ larvae and declined at 6-7 dpf (Figure 3D). This transient increase in connectivity was attenuated in GF larvae, which showed comparatively higher degree at later stages, despite similar numbers of neurons, and levels of spontaneous activity (Figure 2). Clustering coefficient captures local organization by measuring the tendency of neurons to form interconnected groups. This measure showed a similar developmental profile, with increased local clustering at 5 dpf in CVZ larvae followed by a decline at later stages (Figure 3E). As for mean degree, the 5 dpf peak was less pronounced in GF larvae. Nodal efficiency reflects how efficiently individual neurons are integrated with the wider network through direct and indirect paths, providing a measure of network integration. Efficiency was likewise highest at 5 dpf in CVZ larvae and decreased thereafter (Figure 3F), whereas GF larvae showed a flatter developmental trajectory with comparatively elevated values at later stages.

Together, these measures reveal a non-monotonic developmental trajectory of ENS functional network organization. In CVZ larvae, connectivity, local clustering and network integration converge on a transient peak at 5 dpf followed by a decline at later stages. The attenuation of this transition and persistence of comparatively elevated network measures at later stages in GF larvae indicate that microbial colonization shapes the timing and progression of ENS functional network reorganization.

Degree, clustering, and nodal efficiency summarize selected aspects of functional network organization. We next used a method from topological data analysis, persistent homology, which provides a complementary description by tracking the emergence and disappearance of independent loops in the associated neuronal ensembles, or clique complexes, as progressively weaker functional connections are included. The resulting Betti curves describe how loop structure varies across edge-rank thresholds, capturing information that these conventional network summaries do not determine (Blevins et al., 2022). We therefore use persistent homology to investigate whether developmental stage and microbial status are associated with differences in the organization of ENS functional connectivity across these thresholds (Figure 3G). For each fish, β₁ was divided by the number of neurons to obtain a node-normalized Betti curve. Age-wise global multiplier-bootstrap comparisons indicated treatment differences at 5 dpf (*p* = 0.0484) and 7 dpf (*p* = 0.0150). Comparisons at 4 dpf (*p* = 0.4690) and 6 dpf (*p* = 0.3867) did not reach the nominal 0.05 threshold. The test was two-sided and used the common edge-rank interval [0.18, 0.70] at all ages, this interval refers to ranks within the retained edge set, rather than absolute XMAP strengths. This restriction focused the comparisons on intermediate stages of network construction: early stages can contain too few edges to support substantial loop structure, whereas later stages incorporate progressively weaker retained connections that can fill existing loops. The results suggest age-specific differences in loop structure between microbiome state, although they do not establish a treatment-by-age interaction.

We next asked whether developmental changes in network architecture and topology were accompanied by changes in the temporal organization of population activity. To address this, we analysed neuronal avalanches, which describe cascades of spontaneous activity across the neuronal population over time, these avalanches would be prime candidate to drive gut peristalsis (Figure 3H-J, Fig S3).

Avalanche detection was carried with radii of 15 to 60µm, and the results remained consistent at the four scales used, here we report the results at 15µm. We first tested if the avalanche sizes and durations followed a power-law, or a log-normal distribution, ∼85% of the datasets favoured a power-law across avalanche size and durations following a Vuong test. Overall, the ENS stayed in a subcritical state, while the GF larvae showed differences in the cascades over development. To validate those results, we assessed the existence of cascade on time-shuffled data, that led to the disappearance of avalanches showing that it is not driven by data artifacts, but a consequence of coordinated network synchronization.

The fitted power laws showed that avalanche sizes and durations stayed stable over development and were not affected by treatments (p-value>0.05 for all, table S1) (Figure 3H). The ENS displays scale-invariant neuronal avalanches similar to those observed in the brain of larval zebrafish (Ponce-Alvarez et al., 2018). However, it does not display the same critical state as the brain, with exponents outside of the Random Field Ising Model used by Ponce-Alvarez et al., 2018, and above the Mean Field Directed Percolation model (expected τ∼1.5, α∼2, measured τ∼1.74, α∼2.86) (Fontenele, 2019). Furthermore, we measured Deviation from Criticality Coefficient (DCC) between 18 and 67%, as such it seems the ENS sits in a subcritical state especially with regards to long-lasting cascades.

Across microbiome states, we observed significant differences for the Size vs duration exponent (1/σz) for the interaction between microbiome state and developmental age (p-value= 0.017705). The DCC also showed differences for the interaction between microbiome state and age (p-value=0.065916). The cross-over between GF and CVZ between 4 and 6 dpf, Figure 3I) is similar to the ones we observe with our previous analytical approaches. These results show how the microbiome is essential for the normal development of the ENS and the avalanche dynamics.

### Microbial colonization is associated with neuronal and macrophage state changes during ENS maturation

Microbial colonization alters the developmental trajectory of ENS functional organization around the 5-6 dpf period, and we analysed single-cell transcriptomic profiles to investigate the molecular changes associated with microbiota-sensitive ENS development at 6 dpf (Figure 4A, Figure S4, Table 2,3, S5-S6). Sub-clustering of the enteric neurons identified populations consistent with previous single-cell characterization of the larval zebrafish ENS (Kuil et al., 2023), including neural crest progenitors, Schwann cell progenitors, inhibitory motor neurons, sensory IPANs, motor neurons, serotonergic and dopaminergic neurons, and a distinct *phox2bb*-negative differentiated neuronal population Across enteric neurons, GF and CVZ larvae differed in transcriptional programs related to intercellular signalling, such as microbial sensing and neuroimmune signalling, inflammatory lipid signalling; to neuronal circuit function, such as neuronal excitability, synaptic signalling, neurite development and remodelling; as well as metabolism, such as mitochondrial metabolism, proteostasis and protein synthesis (Figure 4C, data S6). The strongest pathway-level differences were concentrated in microbial sensing and neuroimmune response, and inflammatory lipid signalling, both of which were attenuated in GF neurons relative to CVZ. These included responses to bacterial stimuli, immune-effector processes, cellular responses to lipopolysaccharide and lipid-responsive pathways. Consistent with this pattern, complement-related genes including *c3a.1* and *c3a.3* were higher in CVZ neurons.

**Figure 4:**
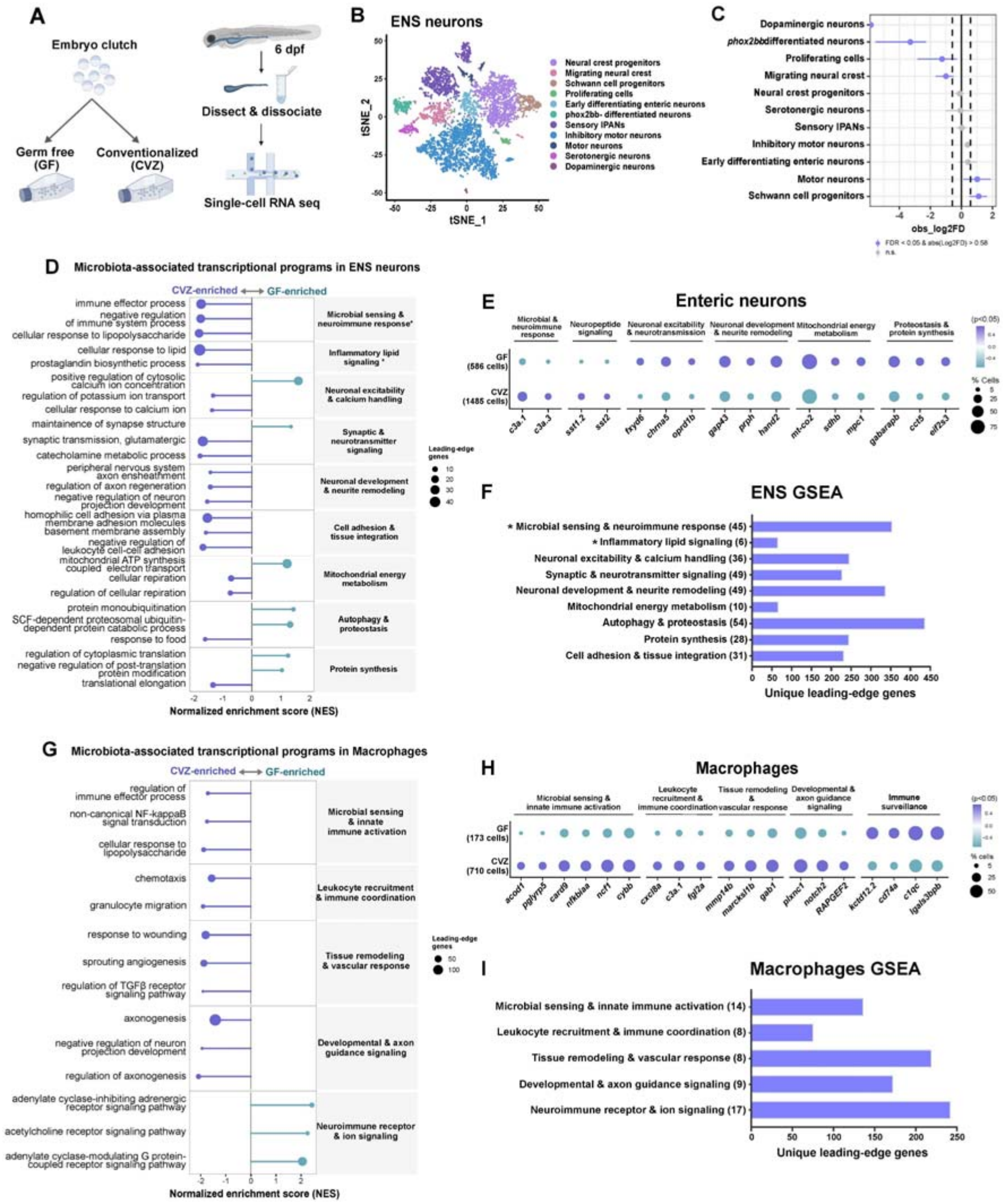
Microbiota-associated transcriptional states in enteric neurons and macrophages at 6 dpf. (A) Experimental design for single-cell transcriptional profiling of the zebrafish intestine in germ-free (GF) and conventionalized (CVZ) larvae at 6 dpf. (B) t-SNE representation of enteric neurons showing transcriptionally defined neuronal subpopulations. (C) scProportionTest analysis comparing the relative abundance of enteric neuronal populations between GF and CVZ larvae. (D-F) Microbiota-associated transcriptional differences in enteric neurons. (D) Gene set enrichment analysis (GSEA) showing representative non-redundant Gene Ontology Biological Process terms enriched in GF or CVZ neurons. Positive normalized enrichment scores (NES) indicate enrichment in GF and negative NES indicate enrichment in CVZ; point size represents the number of leading-edge genes. (E) Dot plot showing representative significantly differentially expressed genes (Benjamini-Hochberg-adjusted *p* < 0.05) associated with selected biological programs. Dot size indicates the percentage of cells expressing each gene and colour indicates scaled average expression. (F) Summary of broader transcriptional programs represented among GSEA leading-edge genes. Bar length indicates the number of unique leading-edge genes assigned to each program and numbers in parentheses indicate the number of associated GO terms. Asterisks indicate programs containing at least one significantly enriched GO term (Benjamini-Hochberg-adjusted *p* < 0.05). (G-I) Microbiota-associated transcriptional differences in intestinal macrophages. (G) GSEA showing representative non-redundant Gene Ontology Biological Process terms enriched in GF or CVZ macrophages. Positive NES values indicate enrichment in GF and negative values indicate enrichment in CVZ. (H) Dot plot showing representative significantly differentially expressed genes associated with selected macrophage transcriptional programs; dot size indicates the percentage of cells expressing each gene and colour indicates scaled average expression. (I) Summary of broader macrophage transcriptional programs represented among GSEA leading-edge genes. Bar length indicates the number of unique leading-edge genes and numbers in parentheses indicate the number of associated GO terms. All GO terms included in the displayed macrophage programs met the significance threshold (Benjamini-Hochberg-adjusted *p* < 0.05).

Inflammatory lipid signalling formed a particularly coherent component of the CVZ neuronal response. Prostaglandin biosynthesis was enriched in CVZ neurons, with an increase in *ptgs1, ptgs2a, ptgs2b, ptges* and *ptgis* genes expression. Thus, microbial colonization was associated not only with neuronal responses to microbial and immune stimuli, but also with a coordinated lipid-signalling program which may influence neuronal physiology.

Beyond these strongest pathway-level effects, transcriptional differences extended across genes associated with neuronal signalling, differentiation and cellular state (Figure 4D,E, Data S5). GF neurons showed higher expression of excitability- and receptor-associated genes including *fxyd6, calm3a, chrna5, kctd12.2* and *oprd1b*, together with neuronal differentiation and neurite-associated genes such as *gap43, prph, hand2* and *maptb*. Conversely, the somatostatin neuropeptide genes *sst1.2* and *sst2* were more highly expressed in CVZ neurons, indicating microbiota-associated differences in neuromodulatory signalling. Given the established role of somatostatin in inhibitory neuromodulation within enteric circuits (Foong et al., 2010; Mihara et al., 1987; Shen & Surprenant, 1993), we further examined its expression within inhibitory motor neurons. Notably, *sst1.2* was among the most strongly downregulated genes in GF inhibitory motor neurons, suggesting microbiota-associated differences in the neuromodulatory properties of this neuronal population (Data S9). In contrast, neither *sst1.2* nor *sst2* was significantly differentially expressed in enteroendocrine cells. This highlights somatostatin-mediated neuromodulation as a candidate pathway through which microbial colonization may influence the functional organization of the developing ENS. Together, these bidirectional transcriptional changes distinguish GF and CVZ neuronal states rather than indicating a uniform reduction of neuronal programs in the absence of microbiota.

Microbial status was also associated with changes in specific neuronal populations. Within this dataset, a *phox2bb*-negative differentiated neuronal population was diminished in GF larvae (Figure 4B). This population expressed *gpm6aa, bcl11ba, rbfox3a, myt1la* and *ebf3a*, consistent with a differentiated neuronal identity. Thus, microbial colonization was not only associated with enteric neurons transcriptional state, but also with changes in specific neuronal populations during ENS maturation.

Since intestinal macrophages closely interact with the ENS (Stakenborg et al., 2025), including in zebrafish (Graves et al., 2021), and engage in reciprocal functional interactions with enteric neurons during development and homeostasis (De Schepper et al., 2018; Matheis et al., 2020; Viola et al., 2023), we next examined whether microbial colonization was associated by changes in macrophage state (Figure 4F-H, data S7, S8). CVZ macrophages showed strong enrichment of microbial sensing and innate immune programs, including responses to bacterial stimuli, NF-κB-associated signalling, chemotaxis and leukocyte recruitment. These changes were accompanied by increased expression of representative microbial-response genes including *acod1, pglyrp5*, consistent with a colonization-responsive macrophage state (Figure 4G-H, data S5).

The CVZ macrophage state extended beyond classical immune activation. Tissue-remodelling and vascular-response programs, including wound response, were enriched together with developmental and guidance-associated programs, including axonogenesis, and regulation of neuron-projection. These gene sets contained components of semaphorin-plexin, Slit and Eph-ephrin signalling. Although these signalling systems are best known for their functions in neural development, they also regulate cytoskeletal organization, adhesion and migration in macrophages (Bhosle et al., 2020; Peng et al., 2016), consistent with an enhanced tissue-interacting and migratory state in CVZ macrophages. On the other hand, GF macrophages showed greater representation of adrenergic, cholinergic and dopamine-associated receptor signalling together with ion-transport pathways.

Together, these findings identify coordinated microbiota-associated changes in enteric neuronal and macrophage states during a period of rapid transition in ENS functional maturation. Colonization was associated with neuronal microbial-response, inflammatory lipid and neuropeptide signalling, together with macrophage innate immune, tissue-remodelling and guidance-associated transcriptional states. In contrast, GF larvae showed altered representation of differentiated neuronal populations, a distinct profile of neuronal signalling and differentiation genes, and a contrasting macrophage state. These molecular differences, especially in somatostatin, coincide with the microbiota-sensitive reorganization of ENS network dynamics across the 5-6 dpf developmental transition.

## Discussion

Our results identify a non-monotonic trajectory of ENS functional development that is shaped by microbial colonization. In conventionalized zebrafish, pairwise functional interactions and multiple measures of network organization peaked around 5 dpf, followed by a decline. Notably, this transient increase occurred despite relatively low calcium-event frequency, indicating a reorganization of collective neuronal activity rather than a simple increase in activity levels. This developmental pattern is reminiscent of spontaneous activity in developing neuronal circuits across the brain, in areas such as s the optic tectum, retina, or cortex (Ackman et al., 2012; Blankenship & Feller, 2010; Molnár et al., 2020; Pietri et al., 2017; Wong et al., 2018). The 5-6 dpf transition coincides with the onset of exogenous feeding and the maturation of gut motility, entrained by interstitial cells of Cajal, acting like pacemaker neurons (Rich et al., 2013; Shepherd & Eisen, 2011). By 6 dpf, event frequency increased as pairwise interactions declined, despite an increase of the enteric neurons, and propagating population activity became more prominent. Thus, the ENS appears to pass through a transient state of high functional coordination before activity becomes more sequential, and spatiotemporally structured.

Network-level analyses supported this interpretation, with graph metrics showing transient increases in local network organization and integrative capacity at 5 dpf. The subsequent decline may reflect the maturation of the network from globally coordinated activity towards more selective and structured interactions. Such transient changes have been observed during critical time points in the central nervous system development (Ackman et al., 2012; Hageter et al., 2023).

The absence of microbial colonization substantially altered this trajectory, attenuating the increase in functional coupling and network organization around 5 dpf, whereas several graph metrics remained comparatively elevated at later stages. The topological comparisons also showed significant differences depending on microbial status during development. While fish live in water all their development, these findings suggest that the microbial colonization plays a particularly important role in shaping the progression of ENS functional network reorganization during the transition to exogenous feeding.

This interpretation is consistent with previous evidence that microbial exposure contributes to ENS development. GF mice show altered myenteric architecture during early development, while microbiota-dependent serotonergic signalling contributes to maturation and plasticity of the adult ENS (Collins et al., 2014; De Vadder et al., 2018). In zebrafish, the microbiota promotes intestinal epithelial and enteroendocrine differentiation (Bates et al., 2006). Our findings extend these observations from cellular composition and tissue architecture to the developmental organization of spontaneous enteric neuronal population activity.

Avalanche size and duration metrics remained stable over time and across microbial status, while the ENS remained in a subcritical state. However, the microbial status affected the spatiotemporal coordination of the avalanches (1/σ exponent), with a recovery in the GF larvae around the 5-6 dpf time period. This makes sense based on the essential physiological role of the gut, that it is not overly sensitive to external perturbations. So, the microbiome state affects the fine tuning of the network, but not its gross functional organization. As our previous results show, these changes are centred around the 5-6 dpf age, giving converging evidence that this timepoint is critical for the ENS maturation. It is likely that defects in pruning because of microbiome-linked effects on the macrophages, would lead to the observed differences.

The transcriptional profiles at 6 dpf points to possible mechanisms for this altered functional trajectory. Enteric neurons differed between GF and CVZ larvae in microbial sensing, neuroimmune signalling and inflammatory lipid signalling, consistent with growing evidence that enteric neurons can integrate signals from the microbial environment (Obata et al., 2020; Willms et al., 2022).

Of particular interest is the reduction in neuronal somatostatin expression in GF larvae, given its established contribution to inhibitory signalling within enteric circuits through the regulation of membrane excitability and inhibitory postsynaptic responses (Foong et al., 2010; Mihara et al., 1987; Shen & Surprenant, 1993). The pronounced reduction in *sst1.2* expression within inhibitory motor neurons, together with the comparatively small changes in somatostatin expression in enteroendocrine cells, raises the possibility that microbial colonization influences intrinsic enteric neuromodulation. Given that enhanced functional coordination in CVZ larvae occurred despite relatively low calcium-event frequency, modulation of inhibitory signalling could contribute to the temporal organization of enteric neuronal activity. Whether microbial signals regulate neuronal somatostatin expression directly, and whether somatostatin signalling contributes to ENS network coordination, remain open questions.

Microbial status was also associated with changes in the *phox2bb*-negative differentiated neuronal population previously reported in the larval zebrafish ENS (Kuil et al., 2023), with a similar *PHOX2B*-negative population reported in humans (Cossais et al., 2019). Little is known about the function of these *phox2bb-*negative neurons, and these are a prime candidate for further studies, spatial validation and sampling across the transition will be needed to determine whether microbial status influences the emergence or maintenance of this population.

Macrophages offer a complementary route through which microbial status could influence ENS maturation. Intestinal macrophages engage in reciprocal, microbiota-sensitive communication with enteric neurons (Graves et al., 2021; Muller et al., 2014). and contribute to neuronal survival and developmental refinement of the ENS (De Schepper et al., 2018; Stakenborg et al., 2025; Viola et al., 2023).

CVZ macrophages showed microbial-response programs together with tissue-remodelling, vascular and guidance-associated signatures, including semaphorin-plexin and Slit-Robo components (Bhosle et al., 2020; Peng et al., 2016). GF macrophages, by contrast, showed greater representation of adrenergic, cholinergic, dopamine-associated receptor and ion-signalling programs. Neural signals can directly regulate intestinal macrophage state; β2-adrenergic signalling, for example, induces distinct tissue-protective programs in muscularis macrophages (Gabanyi et al., 2016; Matheis et al., 2020). This raises an important question: are macrophages simply responding to the altered neuronal activity present in GF larvae, or do changes in macrophage state feed back onto the developing ENS?

Microbiota-dependent changes in epithelial differentiation and gut motility could also contribute to the observed network phenotype (Bates et al., 2006; Willms et al., 2022). The 5-6 dpf transition is a candidate critical period, with the functional and topological differences affected by microbial status. These differences coincide with exogenous feeding and the maturation of gastrointestinal motility, creating a period during which several components of the intestinal environment change simultaneously. Our findings align with evidence from mice, microbial colonization at weaning restored gastrointestinal transit more effectively than interventions in adulthood (Frith et al., 2024).

Together, our findings define a non-monotonic trajectory of ENS functional development in which microbial colonization shapes the temporal organization of neuronal population activity. In the absence of microbiota, this trajectory is altered rather than uniformly suppressed and is accompanied by distinct neuronal and macrophage transcriptional states. These findings identify microbial colonization as an integral component of the developmental environment that shapes the emergence of enteric neural circuit organization. Neurons and bacteria can communicate with one another directly, with neurotransmitters affecting bacteria directly, and conversely, and we are now in a position to identify these pathways in zebrafish (Augustin et al., 2017; Giez et al., 2023; Moura-Alves et al., 2019; Uhlig et al., 2020).

A key next step will be to identify the microbial signals and taxa that influence enteric circuit organization and determine how these inputs interact with the changing physiological environment of the gut to become incorporated into enteric circuit organization. Defining such windows may also have broader relevance to neurodevelopmental conditions in which gastrointestinal dysfunction and altered gut-brain communication are frequently reported. More broadly, identifying periods during which enteric circuits are particularly sensitive to microbial input could help establish when microbiota-dependent influences have the greatest potential to exert lasting effects on gastrointestinal neural function.

## Methods

### Animal care and transgenic lines

All experiments are conducted in accordance with all the relevant ethical regulations under the Australian and Danish ethics approval SBS/341/19 and 2023-15-0201-01411. Nacre zebrafish *(Danio rerio)* embryos expressing *elav3:H2B-GCaMP6s* were used in all the light-sheet microscopy experiments at 3 to 7 dpf (Chen et al., 2013). Adult fish were reared in a Techniplast recirculating housing system on a 14/10-hour light/dark cycle at 28°C. All the larvae were produced by natural spawning and were reared in E3 medium (5 mm NaCl, 0.17 mm KCl, 0.33 mm CaCl_2_, 0.33 mm MgSO_4_, 10^-5^ (w/w) methylene blue, 2 mM HEPES, pH 7.0). At 2-3 dpf, once hatched from their chorions, larvae were screened for GCaMP expression under a fluorescence microscope.

### Germ-free zebrafish derivation

Fish were derived conventionalized (CVZ) or germ-free (GF) as described in (Melancon et al., 2017). Briefly, embryos were treated with antibiotics containing ampicillin (100 µg/mL), kanamycin (5 µg/mL), amphotericin (250 ng/mL) for approximately 4 hours. After 4 hours, embryos were rinsed three times with sterile E3. Next, they were surface sterilized with 0.1% polyvinylpyrrolidone-iodine and 0.003% bleach, with washing with sterile E3 in between steps. For conventionalization, the E3 was inoculated with water from the parental tank. Sterility was assessed by plating media on LB agar at 28°C.

### Sample preparation for calcium imaging

Individual zebrafish larvae were embedded laterally, with their left side upward, in 2% low-melting point agarose (Sigma, A9414) and mounted on a custom-made, 3D-printed imaging chamber (Constantin et al., 2020). Once the agarose had solidified, the chamber was filled with E3 medium. Larvae were allowed to acclimate for a minimum of one hour prior to imaging. The imaging chamber had a base (dimensions) and four corner poles, and its faces were fitted with glass coverslips. On the base, there was a platform (dimensions) where the fish was mounted and secured in position with agarose.

### Light-sheet microscopy

Individually mounted zebrafish larvae were imaged on a custom-built light-sheet microscope (Taylor et al., 2018). Micro-Manager was used to control the microscope. Images were 4× binned, resulting in a final resolution of 640 × 540 pixels (16-bit, 1.7um pixel size) and saved in TIFF format. Around 20-30 horizontal planes capturing the entire ENS volume were imaged per larva with 5 μm increments at 2 Hertz (Hz).

### Processing and analysis of the ENS calcium imaging data

Volumetric calcium-imaging data were acquired as four-dimensional image stacks (x, y, z, t) comprising 20-30 transverse planes per larva. Image stacks were reorganized in ImageJ v1.52c to generate time series for individual *z*-planes. Motion associated with intestinal movement was corrected using deformable image registration implemented in Greedy (https://github.com/pyushkevich/greedy) (Yushkevich et al., 2016). Registered image sequences were subsequently processed using CaImAn (Giovannucci et al., 2019) for segmenting neuronal regions of interest (ROIs), spatial demixing and extraction and denoising of calcium fluorescence traces. The final dataset comprised CVZ/GF larvae as follows: 4 dpf, n = 3/6; 5 dpf, n = 6/7; 6 dpf, n = 7/6; and 7 dpf, n = 3/5. The precises scripts, with all parameters, are available on https://github.com/Vanwallehem-Lab/Functional_ENS_characterization

### Periodicity calculation

To quantify periodicity in ENS population activity, frequency-domain analysis was performed using the MATLAB periodogram function. For each fish, calcium activity traces from identified enteric neurons were arranged as raster plots and sorted according to their temporal activity. Neuronal groups exhibiting visually coordinated activity were manually selected to define a co-active neuronal ensemble. Calcium traces from the selected neurons were averaged to generate a population activity trace for each fish. The power spectral density (PSD) of the population trace was estimated using the periodogram with a sampling frequency of 2 Hz. The frequency corresponding to the maximum spectral power was taken as the dominant frequency of population activity, and the corresponding period was calculated as the inverse of the dominant frequency (*T* = 1/*f*). This approach was used to characterize slow periodic components of coordinated ENS population activity that were not readily captured from the timing of individual neuronal events.

### Construction and quantitative analysis of functional connectivity graphs

Functional connectivity networks were constructed from pairwise cross-map strengths (XMAP) estimated from the activity traces of all identified enteric neurons within each fish using empirical dynamic modelling (https://github.com/SugiharaLab/rEDM) (Takahashi et al., 2023). Cross-map strength matrices were symmetrized, self-connections were excluded by setting diagonal elements to zero, and negative or non- finite values were excluded. Different thresholding approaches were used depending on the network measure, as described below. For degree analysis and network visualization, an absolute cross-map strength threshold of 0.30 was applied, and interactions with strengths ≥0.30 were retained to generate binary adjacency matrices. The degree of each neuron was then calculated as the number of retained connections to other neurons using the Brain Connectivity Toolbox function degrees_und. For clustering coefficient and nodal efficiency, proportional thresholding was applied to retain the strongest 30% of interactions within each network while preserving the corresponding cross-map weights, thereby allowing network topology to be compared at a matched connection density. Weighted clustering coefficients were calculated for individual neurons using the Brain Connectivity Toolbox function clustering_coef_wu. For nodal efficiency, retained interaction weights were converted to connection lengths as the inverse of cross-map strength, such that stronger interactions corresponded to shorter graph distances. Connections absent after thresholding were assigned infinite length, and weighted shortest-path distances were calculated using distance_wei. Nodal efficiency for each neuron was calculated as the mean inverse shortest-path distance from that neuron to all other neurons in the network. Network measures were calculated at the single-neuron level, and pooled across fish within each age and treatment group for group-level statistical analyses using Kolmogorov-Smirnov tests. Group values are presented as mean ± s.e.m. unless otherwise stated. Robustness to threshold selection was assessed across absolute thresholds of 0.2, 0.3 and 0.4 for degree and proportional connection densities of 20%, 30% and 40% for clustering coefficient and nodal efficiency; similar qualitative developmental trajectories were observed across thresholds (Supplementary figure S2).

## Topological data analysis

For each recording, we analysed the XMAP matrix restricted to gut neurons. Matrices were symmetrized by taking the maximum of the two directed weights; negative weights were set to zero and self-connections were excluded. Among positive finite undirected weights, edges at or above the 80th percentile were retained, with a maximum of 15,000 edges per recording. Retained edges were ordered from strongest to weakest and assigned evenly spaced filtration values from 0 to 1. Consequently, this axis describes rank within the retained edge set, rather than a common absolute XMAP threshold.

First persistent homology was computed with Ripser (version 0.6.12) on the resulting clique filtration, using its default coefficient field of order two and a maximum filtration value of 1. Betti curves were evaluated on 201 equally spaced filtration values and divided by the number of neurons in the corresponding recording. Each recording contributed one curve. Treatment summaries were computed across fish rather than by pooling neuronal observations or persistence intervals as independent replicates.

Treatment mean Betti curves were compared separately at each age using a Gaussian multiplier bootstrap with 20,000 draws. The global statistic was the maximum absolute Welch-studentized difference between treatment mean curves over the common filtration interval [0.18, 0.70], including both interval endpoints on the evaluation grid. Independent standard Gaussian weights were applied to centred recording-level curves within each treatment, preserving dependence across filtration positions within a curve. For a group containing n recordings, the Gaussian-weighted sum of centred curves was divided by √[n(n−1)], so that its conditional variance matched the sample-variance contribution to the standard error. Each reported p-value concerns the maximum over the selected filtration grid within that age. Tests were two-sided, and p-values were adjusted across ages.

## Avalanche and criticality analysis

To analyse the presence of avalanches, their sizes and durations, we used the methods from Janbon et al., 2026, while assuming all our neurons were excitatory. We binarized our z-scored dataset using a 3 s.d. threshold, and we used a radius of 15-60 µm in the avalanche detection algorithm. A maximum likelihood estimate approach was used to quantify the power law exponents of each fish, with a minimum avalanche size of 10, and duration of 3, calculated empirically based on the median of the groups. We compared power-law to log-normal distribution for all larvae using a Vuong test, the proportion of larvae favouring a power-law model was analysed with a generalized linear mixed-effect model which showed no statistical difference between groups, with both favouring a power-law model. The deviation from criticality coefficient (DCC), was computed as in Janbon et al., 2026. A linear mixed-model was applied to the results of the avalanche analysis using fitlm in matlab, the fixed-effects are microbiome state and developmental stage, and their interaction. We used ANOVA to run a post-hoc test for significance across microbiome and developmental states.

## Single-cell suspension preparation and single-cell RNA-seq

Single-cell transcriptomics was performed using the commercial 10X Genomics v3.1 platform, following a protocol similar to that described by (Mayseless et al., 2026). Briefly, larvae were anesthetized and the guts were manually dissected under a dissection microscope. Dissected guts were washed twice in 1× DPBS and dissociated in cold DPBS containing 10 mg/mL BI Protease (Sigma, P5380), 0.5 mM EDTA, 25 μL of 20 mg/mL DNase I (Sigma, 10104159001), and 1× B-27 supplement (Thermo Fisher Scientific, 17504044). Protease activity was subsequently stopped by addition of serum. The resulting single-cell suspensions were sequentially passed through 70-μm and 40-μm filters and pelleted by centrifugation. Cells were resuspended in 1× DPBS and counted using a haemocytometer.

Immediately thereafter, cells were loaded onto the Chromium Single Cell 3′ v3.1 platform using a 10x Chromium Controller (10x Genomics). cDNA synthesis and sequencing-library preparation were performed according to the manufacturer’s instructions. Libraries were sequenced at the ETH D-BSSE Genomics Facility (Basel, Switzerland) on an Illumina NovaSeq 6000 using an S4 flow cell and the recommended read-length configuration. Raw sequencing reads (FASTQ files) and processed gene expression count matrices have been deposited in the Gene Expression Omnibus (GEO) under accession number GSE358310.

## Single-cell RNA seq analysis

Raw sequencing data were processed using Cell Ranger v8.0.1 (10x Genomics) to align reads to the zebrafish reference genome (Ensembl GRCz11, release 111) and generate gene expression count matrices. Downstream single-cell RNA-seq analyses were performed using the Seurat R package v5.4.0 (Butler et al., 2018; Y. Hao et al., 2024) in RStudio. Single-cell quality control was performed in Seurat by filtering cells based on library size, gene complexity, mitochondrial content, and library complexity. For each cell, we computed the total number of UMIs (nCount_RNA), the number of detected genes (nFeature_RNA), the fraction of mitochondrial transcripts (percent.mito), and a library complexity metric defined as log10GenesPerUMI = log10(nFeature_RNA) / log10(nCount_RNA). Cells with fewer than 500 UMIs, fewer than 300 detected genes, more than 5,000 detected genes, mitochondrial transcript fraction greater than 15%, or low library complexity (log10GenesPerUMI ≤ 0.8) were excluded. Thresholds were chosen conservatively based on inspection of per-sample QC distributions to remove low-quality barcodes and extreme outliers while retaining biologically representative cell populations.

Differential expression between germ-free (GF) and conventionalized (CVZ) conditions was performed separately within each annotated cell type using FindMarkers. Positive log2 fold-change values indicated higher expression in GF and negative values higher expression in CVZ. To assess whether unequal cell recovery influenced the observed expression patterns, cell populations with unequal numbers of GF and CVZ cells were randomly downsampled to match the size of the smaller group, and expression of selected genes was re-evaluated. The relative expression patterns between GF and CVZ were preserved after downsampling, indicating that these patterns were not driven solely by differences in cell recovery.

Gene set enrichment analysis was performed for each cell type using ranked differential-expression results and Gene Ontology Biological Process terms with gseGO from clusterProfiler. Gene sets containing 10-500 genes were tested. Multiple-testing correction was performed using the Benjamini-Hochberg method, and GO terms with an adjusted (P<0.05) were considered significantly enriched. Positive normalized enrichment scores (NES) indicated enrichment in GF and negative NES values enrichment in CVZ.

To reduce redundancy among enriched GO terms, similarity between leading-edge gene sets was quantified using Jaccard similarity, and overlapping terms were grouped. Representative terms were selected from each group and organized into broader biological themes for visualization. Theme-level summary plots represented the number of unique leading-edge genes associated with each biological theme, with significance indicated when the theme contained at least one significantly enriched GO term. Selected leading-edge genes were visualized using Seurat dot plots.

## Quantification and statistical analysis

Statistical details for each comparison, including the test used and the resulting statistics, are reported in the corresponding figure legend and results.

## Funding and acknowledgements

This work was funded by grants from the Lundbeck Foundation (GCV), the Novo Nordisk Foundation (GCV), Aarhus University (GCV), EMBO Scientific Exchange Grant (RAS) and the Australian Research Council (EKS). We thank Prof. Dr. Alexander F Schier and Prof. Dr. Marek Basler from the University of Basel for hosting Dr Sawale. We thank ZFIN for maintaining the gene database (Bradford et al., 2022).

## Author contributions

Conceptualization: RAS, GCV. Methodology: RAS, JNA, CH, GCV. Investigation: RAS, JNA, GCV. Formal analysis: RAS, MP, CH, GCV. Funding acquisition: EKS, GCV. Project administration: EKS, GCV. Supervision: EKS, CH, GCV. Writing - original draft: RAS, GCV. Writing - review & editing: RAS, JNA, EKS, CH, GCV

## Competing interests

Authors declare that they have no competing interests.

## Data and materials availability

Functional activity data and analysis scripts are available at: https://github.com/Vanwalleghem-Lab/Functional_ENS_characterization. Single-cell RNA-seq data are deposited in the NCBI GEO database under accession number GSE358310.

## Supplemental information

**Figure S1:**
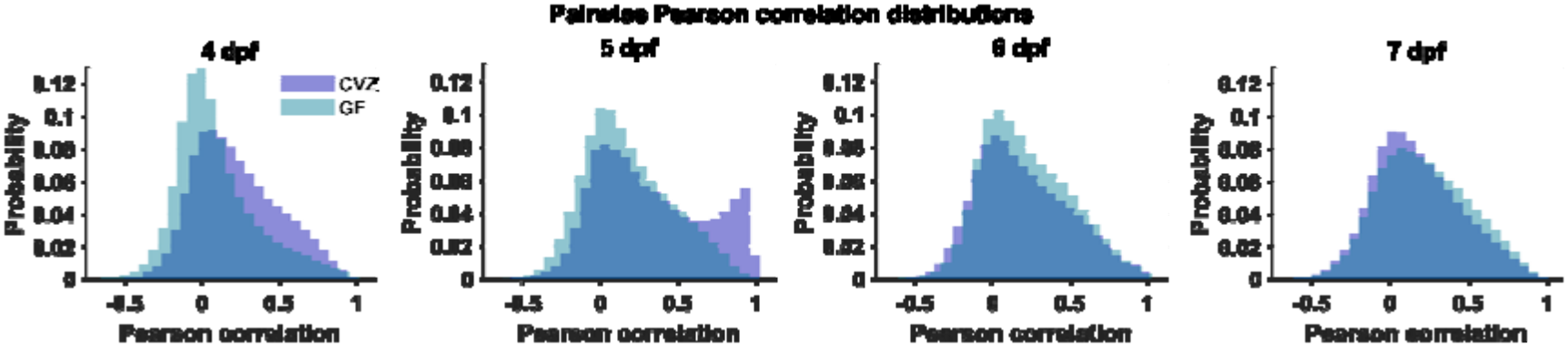
Pairwise neuronal correlations broadly mirror XMAP strength distributions. Pairwise neuronal correlation distributions showed a developmental pattern broadly similar to that observed for XMAP strength distributions, including greater CVZ-GF divergence around 5 dpf and increased overlap at later ages.

**Figure S2:**
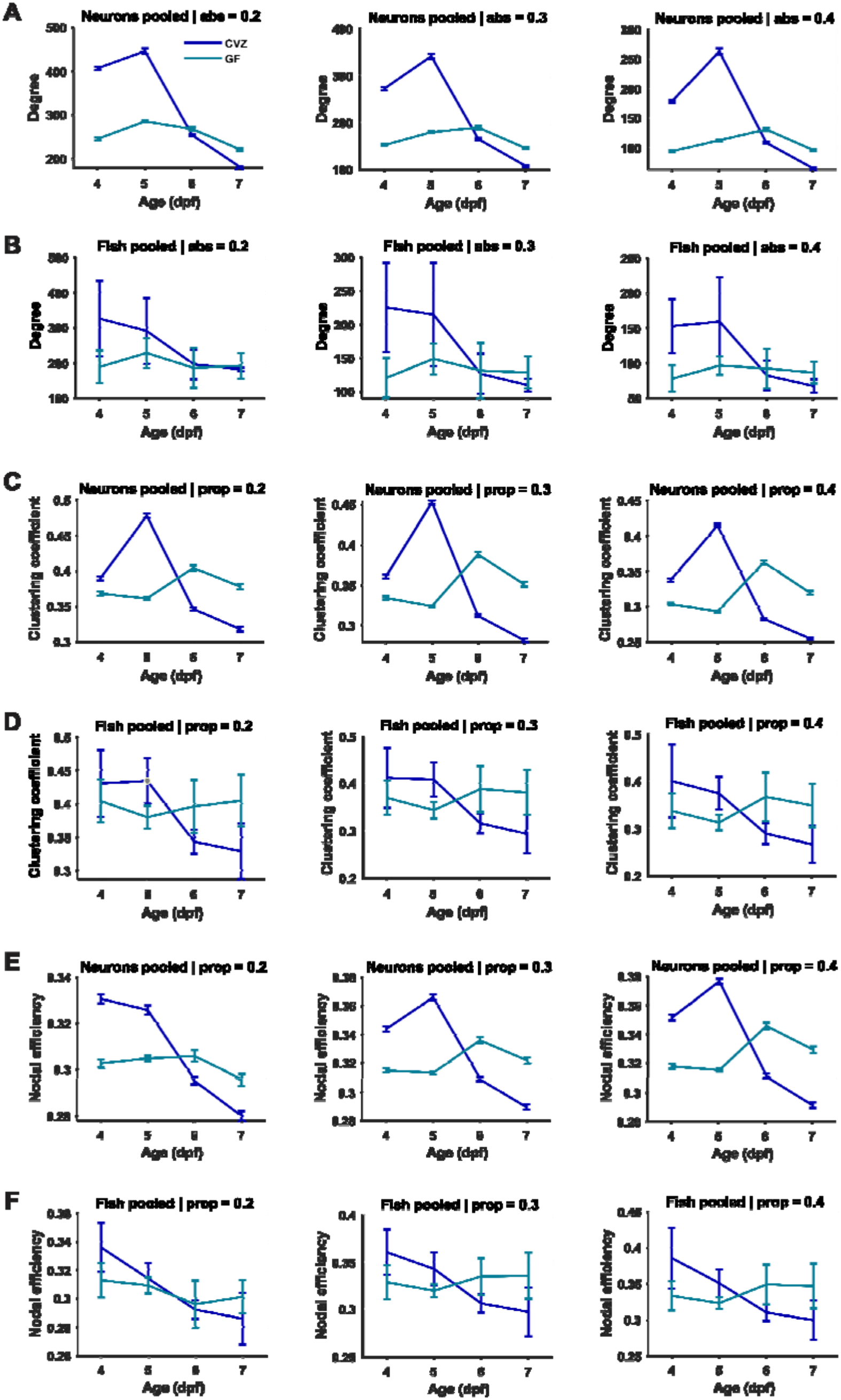
ENS graph metrics show consistent developmental patterns across threshold choices. Degree, clustering coefficient and nodal efficiency across different network thresholds in conventionalized (CVZ) and germ-free (GF) larvae from 4-7 dpf. Across the tested threshold ranges, the principal developmental and treatment-associated patterns were generally consistent. (A,B) Degree calculated using absolute XMAP connectivity thresholds of 0.2, 0.3 and 0.4, shown for neuron-pooled (A) and fish-pooled (B) analyses. (C,D) Weighted clustering coefficient calculated using proportional thresholds of 0.2, 0.3 and 0.4, shown for neuron-pooled (C) and fish-pooled (D) analyses. (E,F) Weighted nodal efficiency calculated using proportional thresholds of 0.2, 0.3 and 0.4, shown for neuron-pooled (E) and fish-pooled (F) analyses. For neuron-pooled analyses, values from ENS neurons were pooled within each treatment and developmental age. For fish-pooled analyses, the corresponding graph metric was first averaged within each larva to obtain a single fish-level value. Lines indicate group means and error bars indicate SEM.

**Figure S3:**
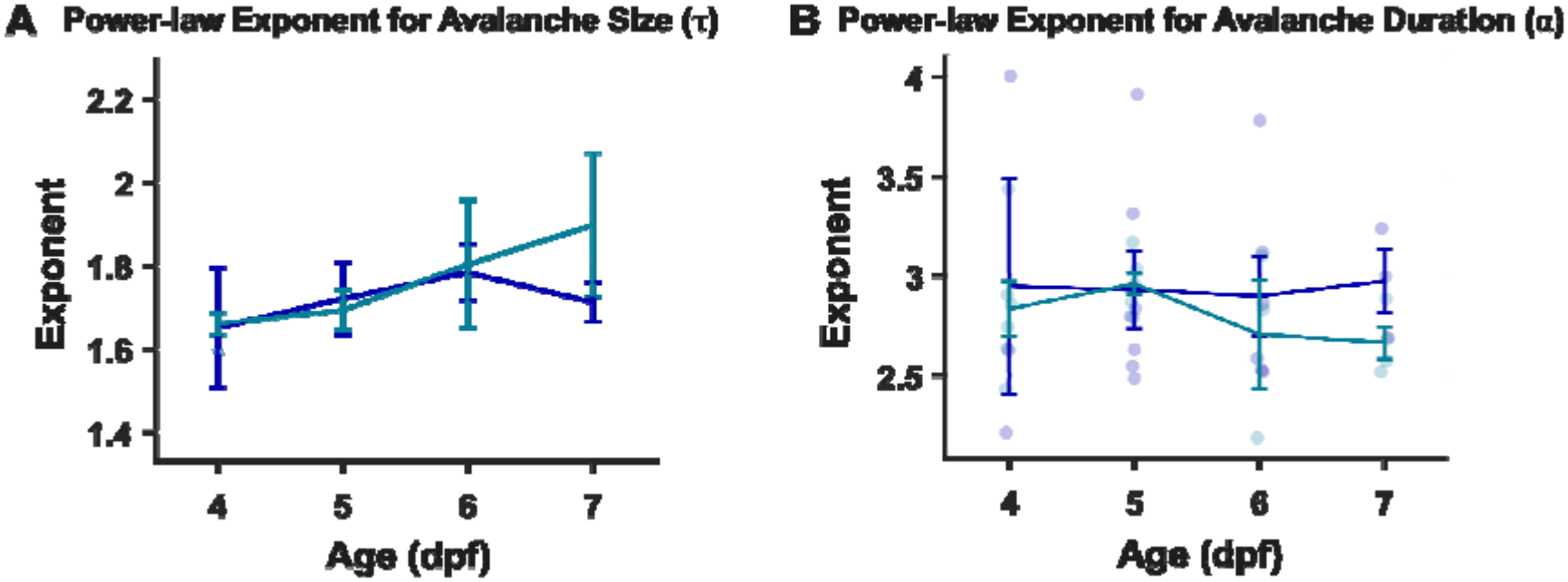
Avalanche power-law exponents across ENS development in CVZ and GF larvae. Avalanche scaling properties in conventionalized (CVZ) and germ-free (GF) larvae from 4-7 dpf. (A) Power-law exponent for avalanche size (τ). (B) Power-law exponent for avalanche duration (α). Across development, both exponent estimates remained within a similar overall range in CVZ and GF larvae, with no strong or persistent separation between treatment groups, indicating that microbiota-dependent differences in ENS critical dynamics are not primarily reflected by large shifts in the individual avalanche exponents themselves. Individual points represent individual larvae. Lines indicate group means and error bars indicate SEM across larvae.

**Figure S4:**
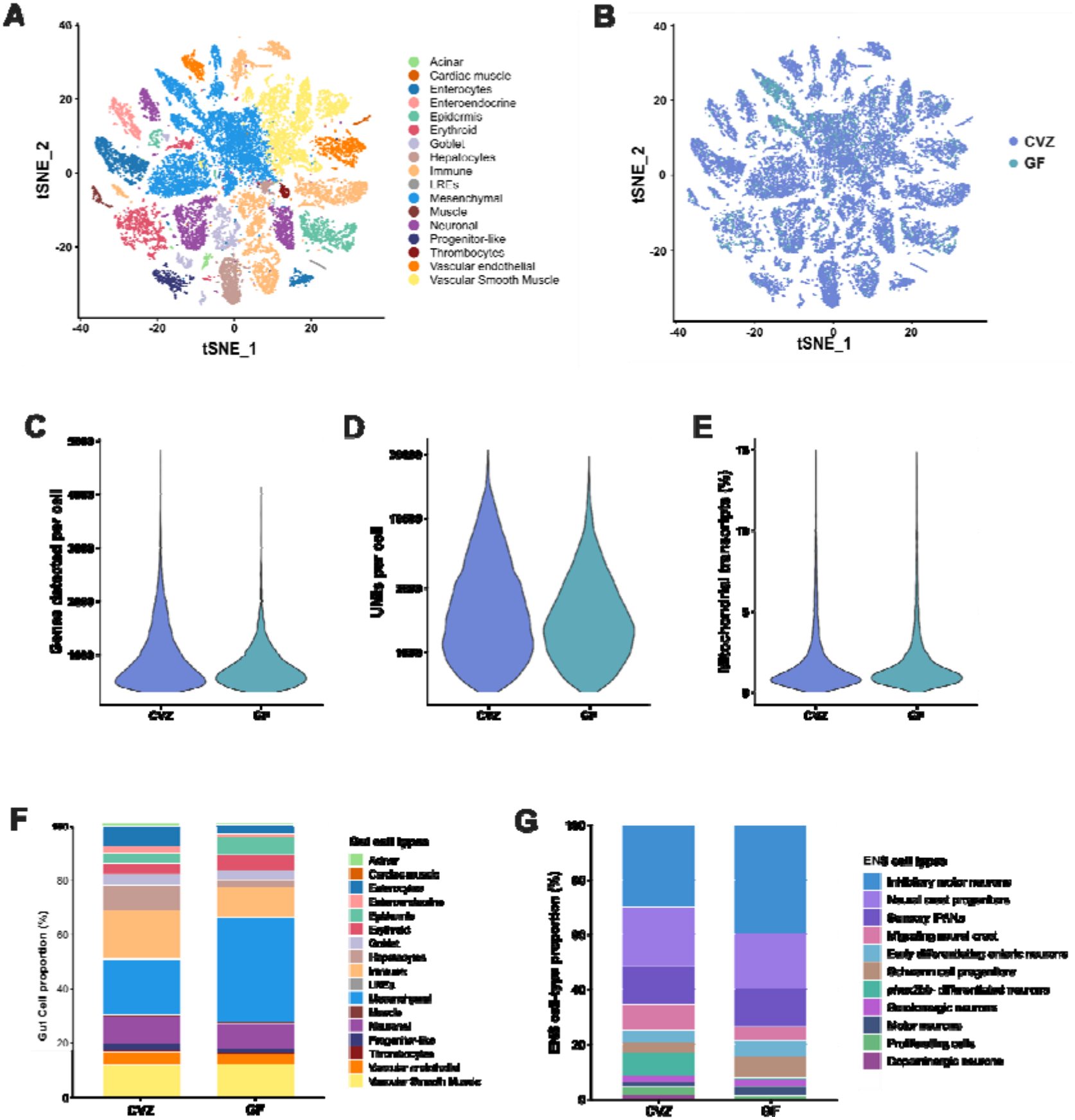
Single-cell RNA-seq overview and quality control of CVZ and GF gut samples. (A) t-SNE representation of the whole-gut single-cell RNA-seq dataset from CVZ and GF larvae, colored by broad annotated cell type. (B) t-SNE representation of the same whole-gut dataset colored by treatment condition, showing the distribution of CVZ and GF cells across the shared transcriptional landscape. (C-E) Quality-control metrics for cells retained for downstream analysis in CVZ and GF samples. Violin plots show the number of genes detected per cell (C), total UMI counts per cell (D), and the percentage of mitochondrial transcripts per cell (E). (F) Relative abundance of broad gut cell types in CVZ and GF larvae at 6 dpf. Stacked bars show the proportion of cells assigned to each annotated cell type within each condition. (G) Relative abundance of ENS neuronal subtypes in CVZ and GF larvae at 6 dpf. Stacked bars show the proportion of cells assigned to each neuronal subtype within the enteric neuronal population of each condition.

**Supplementary Table S1.** : Avalanche metrics across ENS development in CVZ and GF larvae. Summary of avalanche size exponent (τ), duration exponent (α), size–duration scaling exponent (1/σz), and deviation from criticality coefficient (DCC) in conventionalized (CVZ) and germ-free (GF) larvae from 4–7 dpf. Values are presented as mean ± SD.

| **Treatment** | **Age (dpf)** | **Size exponent (τ)** | **Duration exponent (α)** | **Size vs duration (1/σz)** | **DCC (%)** |
|---|---|---|---|---|---|
| CVZ | 4dpf | 1,65 ± 0,25 | 2,95 ± 0,94 | 1,89 ± 0,42 | 34,92 ± 15,32 |
| CVZ | 5dpf | 1,72 ± 0,23 | 2,93 ± 0,51 | 1,62 ± 0,3 | 38,94 ± 21,63 |
| CVZ | 6dpf | 1,78 ± 0,16 | 2,9 ± 0,49 | 1,47 ± 0,32 | 37,95 ± 16,01 |
| CVZ | 7dpf | 1,71 ± 0,08 | 2,97 ± 0,27 | 1,62 ± 0,65 | 42,65 ± 16,56 |
| GF | 4dpf | 1,66 ± 0,07 | 2,83 ± 0,34 | 0,88 ± 0,39 | 66,96 ± 14,7 |
| GF | 5dpf | 1,69 ± 0,12 | 2,96 ± 0,13 | 1,57 ± 0,5 | 41,48 ± 28,07 |
| GF | 6dpf | 1,8 ± 0,26 | 2,7 ± 0,47 | 1,77 ± 0,38 | 18,23 ± 9,19 |
| GF | 7dpf | 1,9 ± 0,34 | 2,66 ± 0,16 | 1,36 ± 0,25 | 28,44 ± 23,72 |

**Supplementary Table S2.**
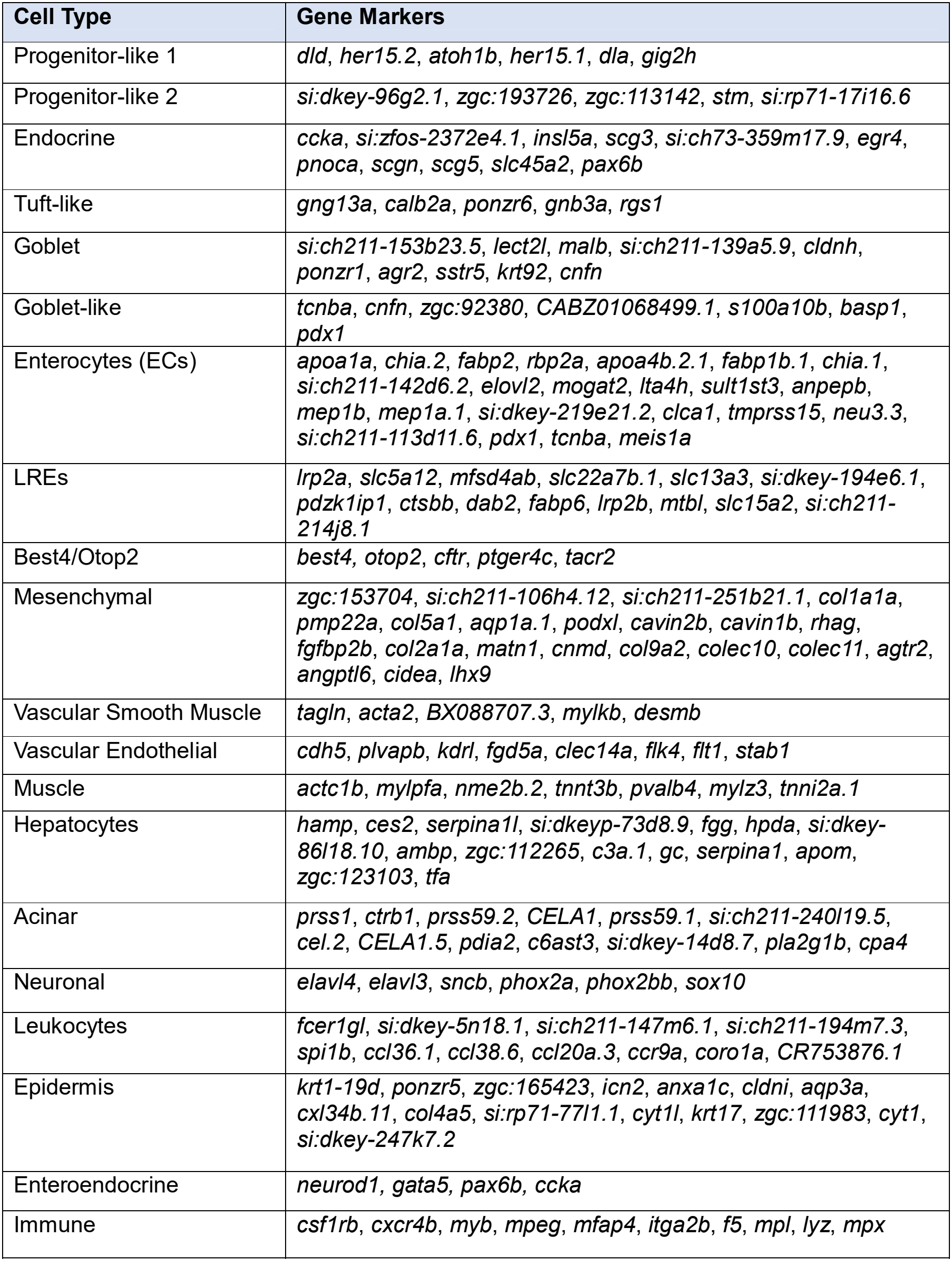
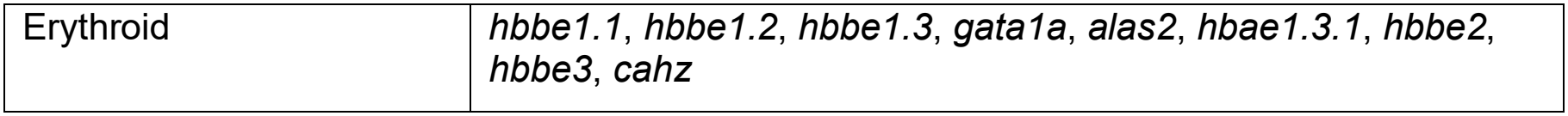
: Representative marker genes used to identify and annotate major gut cell populations in the whole-gut single-cell RNA-seq dataset.

| **Cell Type** | **Gene Markers** |
|---|---|
| Progenitor-like 1 | *dld*, *her15.2*, *atoh1b*, *her15.1*, *dla*, *gig2h* |
| Progenitor-like 2 | *si:dkey-96g2.1*, *zgc:193726*, *zgc:113142*, *stm*, *si:rp71-17i16.6* |
| Endocrine | *ccka*, *si:zfos-2372e4.1*, *insl5a*, *scg3*, *si:ch73-359m17.9*, *egr4*, *pnoca*, *scgn*, *scg5*, *slc45a2*, *pax6b* |
| Tuft-like | *gng13a*, *calb2a*, *ponzr6*, *gnb3a*, *rgs1* |
| Goblet | *si:ch211-153b23.5*, *lect2l*, *malb*, *si:ch211-139a5.9*, *cldnh*, *ponzr1*, *agr2*, *sstr5*, *krt92*, *cnfn* |
| Goblet-like | *tcnba*, *cnfn*, *zgc:92380*, *CABZ01068499.1*, *s100a10b*, *basp1*, *pdx1* |
| Enterocytes (ECs) | *apoa1a*, *chia.2*, *fabp2*, *rbp2a*, *apoa4b.2.1*, *fabp1b.1*, *chia.1*, *si:ch211-142d6.2*, *elovl2*, *mogat2*, *lta4h*, *sult1st3*, *anpepb*, *mep1b*, *mep1a.1*, *si:dkey-219e21.2*, *clca1*, *tmprss15*, *neu3.3*, *si:ch211-113d11.6*, *pdx1*, *tcnba*, *meis1a* |
| LREs | *lrp2a*, *slc5a12*, *mfsd4ab*, *slc22a7b.1*, *slc13a3*, *si:dkey-194e6.1*, *pdzk1ip1*, *ctsbb*, *dab2*, *fabp6*, *lrp2b*, *mtbl*, *slc15a2*, *si:ch211-214j8.1* |
| Best4/Otop2 | *best4, otop2*, *cftr*, *ptger4c*, *tacr2* |
| Mesenchymal | *zgc:153704*, *si:ch211-106h4.12*, *si:ch211-251b21.1*, *col1a1a*, *pmp22a*, *col5a1*, *aqp1a.1*, *podxl*, *cavin2b*, *cavin1b*, *rhag*, *fgfbp2b*, *col2a1a*, *matn1*, *cnmd*, *col9a2*, *colec10*, *colec11*, *agtr2*, *angptl6*, *cidea*, *lhx9* |
| Vascular Smooth Muscle | *tagln*, *acta2*, *BX088707.3*, *mylkb*, *desmb* |
| Vascular Endothelial | *cdh5*, *plvapb*, *kdrl*, *fgd5a*, *clec14a*, *flk4*, *flt1*, *stab1* |
| Muscle | *actc1b*, *mylpfa*, *nme2b.2*, *tnnt3b*, *pvalb4*, *mylz3*, *tnni2a.1* |
| Hepatocytes | *hamp*, *ces2*, *serpina1l*, *si:dkeyp-73d8.9*, *fgg*, *hpda*, *si:dkey-86l18.10*, *ambp*, *zgc:112265*, *c3a.1*, *gc*, *serpina1*, *apom*, *zgc:123103*, *tfa* |
| Acinar | *prss1*, *ctrb1*, *prss59.2*, *CELA1*, *prss59.1*, *si:ch211-240l19.5*, *cel.2*, *CELA1.5*, *pdia2*, *c6ast3*, *si:dkey-14d8.7*, *pla2g1b*, *cpa4* |
| Neuronal | *elavl4*, *elavl3*, *sncb*, *phox2a*, *phox2bb*, *sox10* |
| Leukocytes | *fcer1gl*, *si:dkey-5n18.1*, *si:ch211-147m6.1*, *si:ch211-194m7.3*, *spi1b*, *ccl36.1*, *ccl38.6*, *ccl20a.3*, *ccr9a*, *coro1a*, *CR753876.1* |
| Epidermis | *krt1-19d*, *ponzr5*, *zgc:165423*, *icn2*, *anxa1c*, *cldni*, *aqp3a*, *cxl34b.11*, *col4a5*, *si:rp71-77l1.1*, *cyt1l*, *krt17*, *zgc:111983*, *cyt1*, *si:dkey-247k7.2* |
| Enteroendocrine | *neurod1, gata5, pax6b, ccka* |
| Immune | *csf1rb*, *cxcr4b*, *myb*, *mpeg*, *mfap4*, *itga2b*, *f5*, *mpl*, *lyz*, *mpx* |
| Erythroid | *hbbe1.1*, *hbbe1.2*, *hbbe1.3*, *gata1a*, *alas2*, *hbae1.3.1*, *hbbe2*, *hbbe3*, *cahz* |

**Supplementary Table S3.** : Representative marker genes used to identify and annotate enteric neuronal clusters in the single-cell RNA-seq dataset.

| **Cluster** | **Marker genes** |
|---|---|
| Schwann cell progenitors (SCP) | *mmp17b, rgcc, entpd3, col18a1b, krt94, crip1, scn1ba* |
| Proliferating cells | *pcna* |
| Neural crest progenitors | *scn4ab, scn1ba, id1, tmem176* |
| Migrating neural crest | *rbp4,ifitm1* |
| Sensory IPANs | *tac3a, slc18a3a, nmu, pnoca, chata, calb2a* |
| Motor neurons | *isl2a, six1b, tmeff2b* |
| phox2bb- differentiated neurons | *gpm6aa, map2* |
| Serotonergic/Dopaminergic neurons | *slc6a4b, tph1b, ddc,dbh,th* |
| Inhibitory motor neurons | *vipb, islr2, nos1, atp2b3a, adcyap1b, dgkaa, vip* |

Supplementary Data S5: Differentially expressed genes in GF versus CVZ enteric neurons List of differentially expressed genes identified in enteric neurons from GF versus CVZ larvae at 6 dpf. For each gene, the table reports the nominal *P* value (p_val), average log2 fold change (avg_log2FC), proportion of cells expressing the gene in each condition (pct.1 and pct.2), adjusted *P* value (p_val_adj), −log10-transformed nominal *P* value (neg_log10_p), and difference in the proportion of expressing cells between conditions (pct_diff). Positive avg_log2FC values indicate higher expression in GF neurons, whereas negative values indicate higher expression in CVZ neurons.

Supplementary Data S6: Gene set enrichment analysis (GSEA) analysis of microbiota-associated transcriptional programs in enteric neurons. Gene set enrichment analysis using Gene Ontology (GO) Biological Process terms comparing enteric neurons from GF and CVZ larvae at 6 dpf. Negative normalized enrichment scores (NES) indicate enrichment in CVZ neurons, whereas positive NES indicate enrichment in GF neurons. Functionally overlapping enriched GO terms were grouped using Jaccard similarity based on overlap of their leading-edge genes. All_ENS_GO_terms contains all GSEA-enriched GO terms assigned to the predefined ENS-relevant biological programs, together with enrichment direction, NES, nominal *P* value, adjusted *P* value, gene-set size and leading-edge genes. All_Jaccard_clusters contains all nonredundant clusters obtained after Jaccard reduction, including the representative GO term for each cluster, the number and identity of GO terms grouped within the cluster, within-cluster Jaccard similarity and the combined set of leading-edge genes. Figure_clusters contains the subset of representative nonredundant clusters selected for visualization in the GSEA summary figure 4C, together with the total number of GO terms and nonredundant clusters within each biological program. Program_summary summarizes each biological program by the number of assigned GO terms, number of nonredundant Jaccard clusters and number of unique leading-edge genes used in Figure 4E. Significant_GO_terms contains the subset of ENS-enriched GO terms reaching FDR significance. Direction_counts reports the number of enriched GO terms assigned to each biological program according to enrichment direction (CVZ or GF). Excluded_terms lists GO terms omitted from the ENS-focused summary because they represented predefined biological domains unrelated to the study focus; these terms were retained in the original GSEA analysis.

Supplementary Data S7: Differentially expressed genes in GF versus CVZ macrophages. List of differentially expressed genes identified in macrophages from GF versus CVZ larvae at 6 dpf. For each gene, the table reports the nominal *P* value (p_val), average log2 fold change (avg_log2FC), proportion of cells expressing the gene in each condition (pct.1 and pct.2), adjusted *P* value (p_val_adj), −log10-transformed nominal *P* value (neg_log10_p), and difference in the proportion of expressing cells between conditions (pct_diff). Positive avg_log2FC values indicate higher expression in GF macrophages, whereas negative values indicate higher expression in CVZ macrophages.

Supplementary Data S8: Gene set enrichment analysis (GSEA) analysis of microbiota-associated transcriptional programs in macrophages. Gene set enrichment analysis using Gene Ontology (GO) Biological Process terms comparing macrophages from GF and CVZ larvae at 6 dpf. Negative NES indicate enrichment in CVZ macrophages, whereas positive NES indicate enrichment in GF macrophages. The macrophage analysis was restricted to FDR-significant enriched GO terms, and functionally overlapping terms were grouped using Jaccard similarity based on overlap of their leading-edge genes. All_Macrophage_GO_terms contains all FDR-significant enriched GO terms assigned to the predefined macrophage biological programs, together with enrichment direction, NES, nominal *P* value, adjusted *P* value, gene-set size and leading-edge genes. All_Jaccard_clusters contains all nonredundant clusters obtained after Jaccard reduction, including the representative GO term, constituent GO terms, cluster similarity measures and combined leading-edge genes. Figure_clusters contains the representative nonredundant clusters selected for visualization in the macrophage GSEA summary figure 4F. Program_summary summarizes each macrophage biological program by the number of assigned enriched GO terms, number of nonredundant Jaccard clusters and number of unique leading-edge genes used in Figure 4H. Direction_counts reports the number of enriched GO terms within each biological program according to enrichment direction (CVZ or GF). Excluded_terms lists FDR-significant GO terms omitted from the macrophage-focused summary because they matched predefined unrelated biological domains. Unassigned_terms contains FDR-significant GO terms that were not excluded but did not match any of the predefined macrophage biological programs.

Supplementary Data S9: List of differentially expressed genes identified in inhibitory motor neurons from GF versus CVZ larvae at 6 dpf. For each gene, the table reports the nominal P value (p_val), average log2 fold change (avg_log2FC), proportion of cells expressing the gene in each condition (pct.1 and pct.2), adjusted P value (p_val_adj), −log10-transformed nominal P value (neg_log10_p), and difference in the proportion of expressing cells between conditions (pct_diff). Positive avg_log2FC values indicate higher expression in GF inhibitory motor neurons, whereas negative values indicate higher expression in CVZ inhibitory motor neurons.

## Notes

### Competing Interest Statement

The authors have declared no competing interest.

