## Supplementary figures and images for "Enteric nervous system undergoes microbiota-sensitive functional network reorganization during an early critical period"

### Figure S1

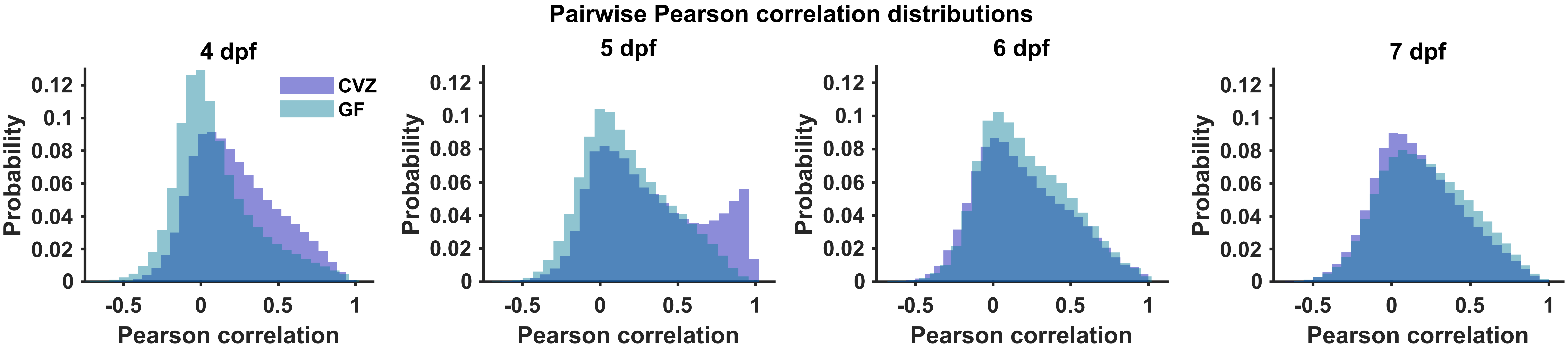

Pairwise Pearson correlation distributions
4 dpf
Probability
0.12
0.1
0.08
0.06
0.04
0.02
0
-0.5
0
0.5
1
Pearson correlation
CVZ
GF
5 dpf
Probability
0.12
0.1
0.08
0.06
0.04
0.02
0
-0.5
0
0.5
1
Pearson correlation
6 dpf
Probability
0.12
0.1
0.08
0.06
0.04
0.02
0
-0.5
0
0.5
1
Pearson correlation
7 dpf
Probability
0.12
0.1
0.08
0.06
0.04
0.02
0
-0.5
0
0.5
1
Pearson correlation

### Figure S2

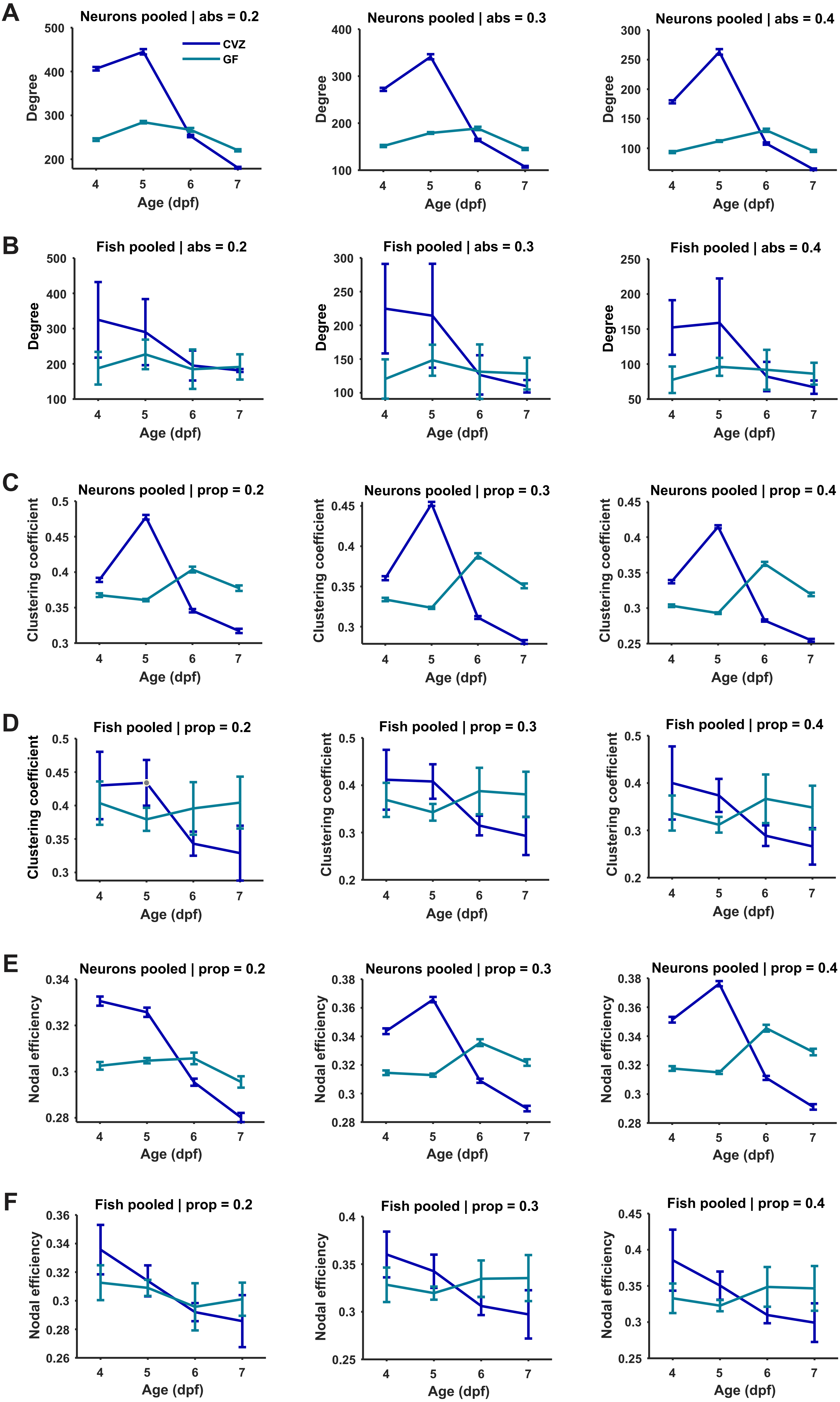

A
Neurons pooled | abs = 0.2
Degree
500
400
300
200
4 5 6 7
Age (dpf)
CVZ
GF
Neurons pooled | abs = 0.3
Degree
400
300
200
100
4 5 6 7
Age (dpf)
Neurons pooled | abs = 0.4
Degree
300
250
200
150
100
4 5 6 7
Age (dpf)
B
Fish pooled | abs = 0.2
Degree
500
400
300
200
100
4 5 6 7
Age (dpf)
Fish pooled | abs = 0.3
Degree
300
250
200
150
100
4 5 6 7
Age (dpf)
Fish pooled | abs = 0.4
Degree
250
200
150
100
50
4 5 6 7
Age (dpf)
C
Neurons pooled | prop = 0.2
Clustering coefficient
0.5
0.45
0.4
0.35
0.3
4 5 6 7
Age (dpf)
Neurons pooled | prop = 0.3
Clustering coefficient
0.45
0.4
0.35
0.3
4 5 6 7
Age (dpf)
Neurons pooled | prop = 0.4
Clustering coefficient
0.45
0.4
0.35
0.3
0.25
4 5 6 7
Age (dpf)
D
Fish pooled | prop = 0.2
Clustering coefficient
0.5
0.45
0.4
0.35
0.3
4 5 6 7
Age (dpf)
Fish pooled | prop = 0.3
Clustering coefficient
0.5
0.4
0.3
0.2
4 5 6 7
Age (dpf)
Fish pooled | prop = 0.4
Clustering coefficient
0.5
0.4
0.3
0.2
4 5 6 7
Age (dpf)
E
Neurons pooled | prop = 0.2
Nodal efficiency
0.34
0.32
0.3
0.28
4 5 6 7
Age (dpf)
Neurons pooled | prop = 0.3
Nodal efficiency
0.38
0.36
0.34
0.32
0.3
0.28
4 5 6 7
Age (dpf)
Neurons pooled | prop = 0.4
Nodal efficiency
0.38
0.36
0.34
0.32
0.3
0.28
4 5 6 7
Age (dpf)
F
Fish pooled | prop = 0.2
Nodal efficiency
0.36
0.34
0.32
0.3
0.28
0.26
4 5 6 7
Age (dpf)
Fish pooled | prop = 0.3
Nodal efficiency
0.4
0.35
0.3
0.25
4 5 6 7
Age (dpf)
Fish pooled | prop = 0.4
Nodal efficiency
0.45
0.4
0.35
0.3
0.25
4 5 6 7
Age (dpf)

### Figure S3

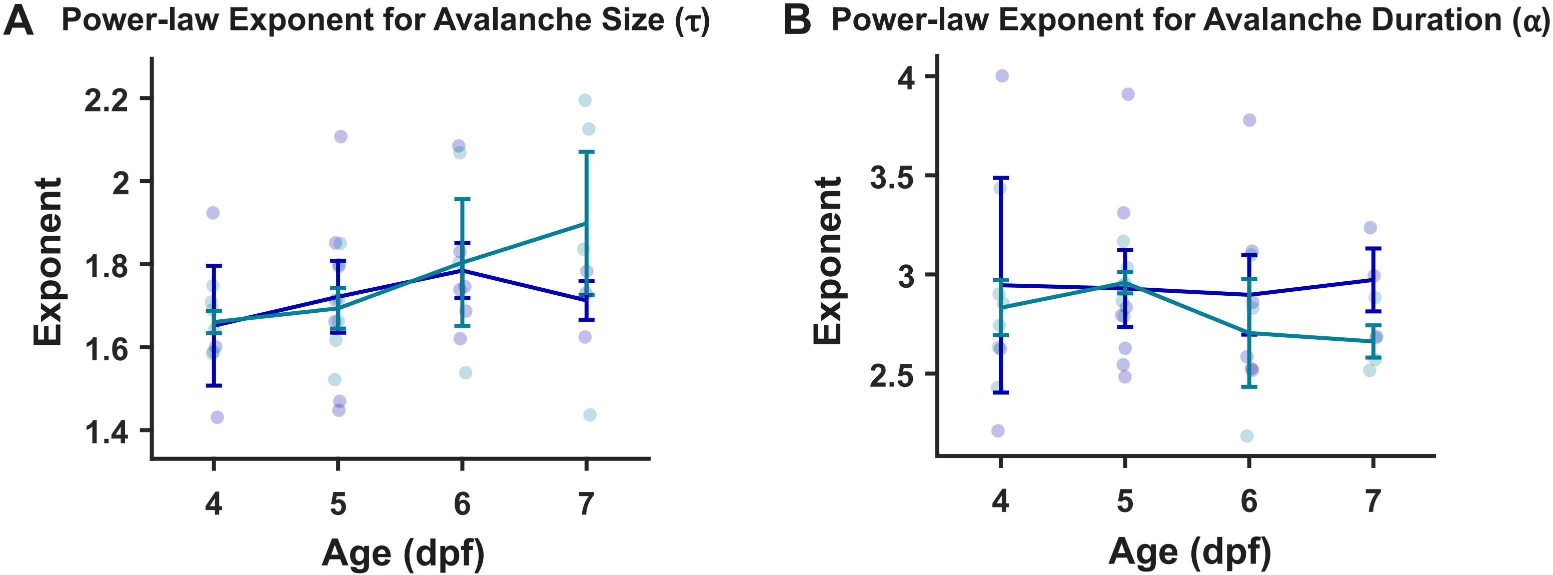

A
Power-law Exponent for Avalanche Size (τ)
Exponent
2.2
2
1.8
1.6
1.4
4
5
6
7
Age (dpf)
B
Power-law Exponent for Avalanche Duration (α)
Exponent
4
3.5
3
2.5
4
5
6
7
Age (dpf)

### Figure S4

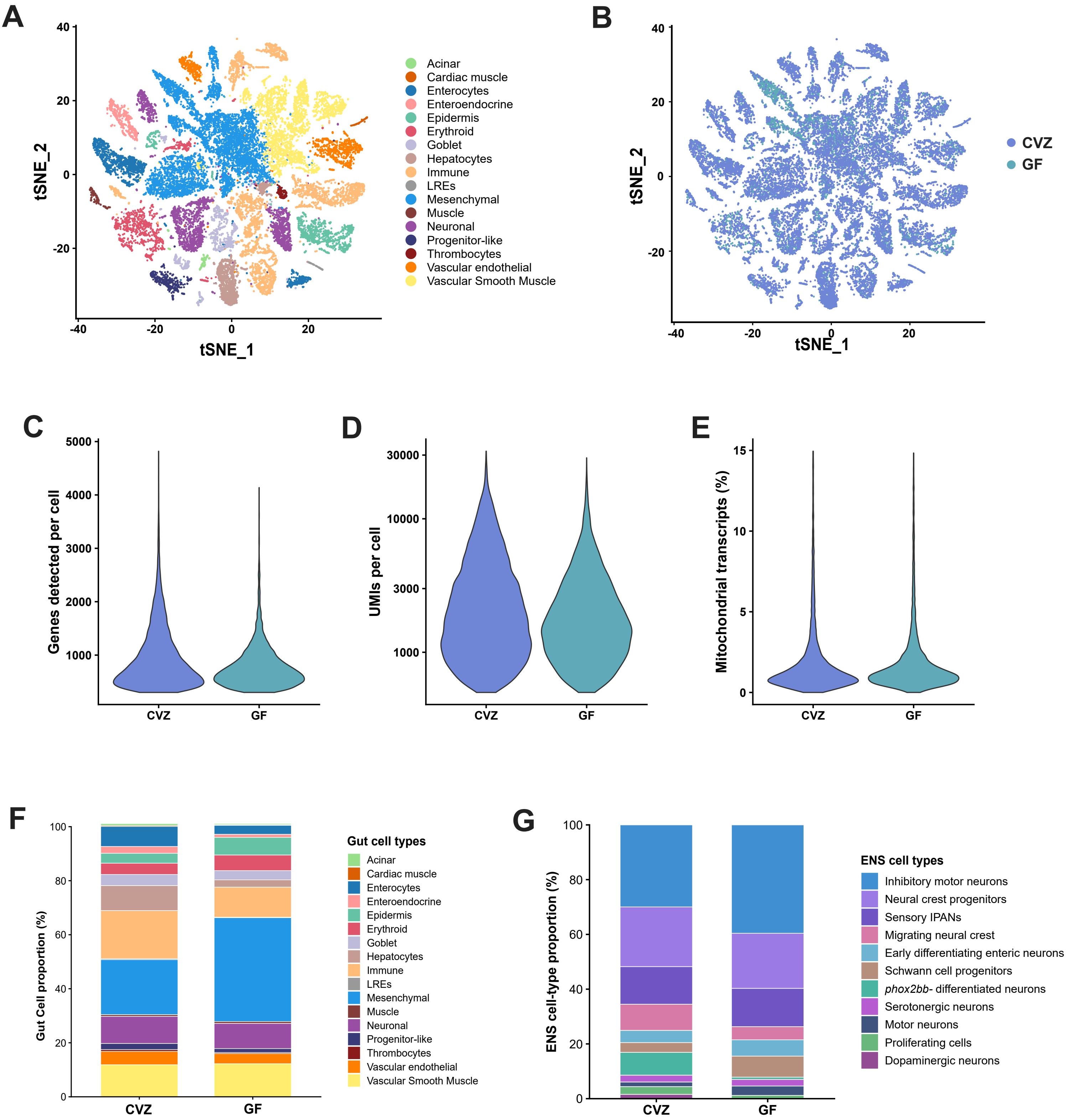


A
tSNE_2
40
20
0
-20
-40
-20
0
20
tSNE_1
Acinar
Cardiac muscle
Enterocytes
Enteroendocrine
Epidermis
Erythroid
Goblet
Hepatocytes
Immune
LREs
Mesenchymal
Muscle
Neuronal
Progenitor-like
Thrombocytes
Vascular endothelial
Vascular Smooth Muscle

B
tSNE_2
40
20
0
-20
-40
-20
0
20
tSNE_1
CVZ
GF

C
Genes detected per cell
5000
4000
3000
2000
1000
CVZ
GF

D
UMIs per cell
30000
10000
3000
1000
CVZ
GF

E
Mitochondrial transcripts (%)
15
10
5
0
CVZ
GF

F
Gut Cell proportion (%)
100
80
60
40
20
0
CVZ
GF
Gut cell types
Acinar
Cardiac muscle
Enterocytes
Enteroendocrine
Epidermis
Erythroid
Goblet
Hepatocytes
Immune
LREs
Mesenchymal
Muscle
Neuronal
Progenitor-like
Thrombocytes
Vascular endothelial
Vascular Smooth Muscle

G
ENS cell-type proportion (%)
100
80
60
40
20
0
CVZ
GF
ENS cell types
Inhibitory motor neurons
Neural crest progenitors
Sensory IPANs
Migrating neural crest
Early differentiating enteric neurons
Schwann cell progenitors
*phox2bb*- differentiated neurons
Serotonergic neurons
Motor neurons
Proliferating cells
Dopaminergic neurons
